# H3.3K36 methylation links Complex I dysfunction to immune surveillance and longevity

**DOI:** 10.64898/2026.12.07.771842

**Authors:** Beijia Xie, Mrityunjoy Mondal, Rossella Erminia Ciliberti, Ioanna-Maria Menegatou, Yiru Wang, Felix Langerscheidt, Antonia Piazzesi, Elena De Domenico, Stefan Paulusch, Eileen Clemens, Madeleine Craske, Marc D. Beyer, Dan Ehninger, Thorsten Hoppe, Daniele Bano

**Affiliations:** German Center for Neurodegenerative Diseases (DZNE), Bonn, Germany; Institute for Genetics; Cologne Excellence Cluster on Cellular Stress Responses in Aging-Associated Diseases; Center for Molecular Medicine Cologne, University of Cologne, Cologne Germany; PRECISE Platform for Single Cell Genomics and Epigenomics, DZNE and University of Bonn and West German Genome Center, 53127, Bonn, Germany; School of Medicine, Medical Sciences and Nutrition, Institute of Medical Sciences, University of Aberdeen, Aberdeen, UK; Active Motif, Inc. Carlsbad, CA 92008, USA

**Author notes:** Correspondence: Dr. Daniele Bano, Deutsches Zentrum für Neurodegenerative Erkrankungen (DZNE) Venusberg-Campus 1, Gebäude 99, 53127 Bonn (Germany). These authors contributed equally (Mrityunjoy Mondal, Rossella Erminia Ciliberti).

## Abstract

Mitochondria orchestrate intracellular signaling by linking metabolic states to transcriptional reprogramming. Although perturbations in mitochondrial bioenergetics are known to activate cellular surveillance mechanisms, the epigenetic landscapes that shape these transcriptional responses remain poorly defined. Here we identify H3.3K36-dependent chromatin regulation as a key determinant of immune homeostasis in mitochondrial Complex I deficient cells. We demonstrate that expression of the dominant-negative histone variant H3.3K36M shortens the lifespan of Complex I-deficient, but not Complex III-mutant, *Caenorhabditis elegans*. This lifespan reduction is associated with persistent activation of innate immune genes, including those involved in antiviral response. Notably, feeding nematodes with exogenous double-stranded RNAs restores transcriptional homeostasis and lifespan, whereas inhibition of the nuclear RNAi-defective (NRDE) complex attenuates the inflammatory phenotype associated with H3.3K36M expression. Together, our findings establish H3.3K36 methylation as an important epigenetic link between mitochondrial stress and innate immune surveillance pathways, thereby revealing mechanistic insights into organismal adaptation to mitochondrial Complex I dysfunction.

## Introduction

Mitochondria lie at the metabolic crossroad between catabolism and anabolism. They drive ATP production via oxidative phosphorylation (OXPHOS) and supply metabolic intermediates that are transported to the cytosol or other organelles (Monzel *et al*, 2023; Spinelli & Haigis, 2018). However, their multifaceted roles in cell physiology go beyond metabolism, with a growing literature indicating a critical function in inflammatory signaling (Mills *et al*, 2017). Since many xenobiotic toxins (e.g., phenazines, cyanide, antimycin, oligomycin) target mitochondrial respiratory complexes, there is an evolutionary advantage for cells to interpret OXPHOS inhibition and other perturbations as early signs of potential infections (Ghosh & Singh, 2026). Driven by the mutualistic host-microbe interactions, eukaryotes have evolved surveillance systems to detect mitochondria-derived molecules (Mills *et al*., 2017), (e.g., reactive oxygen species (ROS), metabolic intermediates) that can prime type-I interferon responses and the inflammasome activation (Gong *et al*, 2020; Heneka *et al*, 2018). Likewise, mitochondrial perturbations can cause the release of mitochondrial components into the cytosol, which are then sensed by a wide range of cytosolic pattern-recognition receptors, such as RNA helicase retinoic acid-inducible gene I (RIG-I) and melanoma differentiation-associated protein 5 (MDA5) (van Huizen & Gack, 2025). Mitochondria-derived RNAs bearing uncapped 5’-triphosphate ends can mimic structural features of viral RNAs and therefore activate RIG-I (Chen & Hur, 2022). Upon RNA binding, RIG-I undergoes conformational changes that expose its CARD domains and promote its translocation from the cytosol to intracellular membranes (i.e., mitochondria, mitochondria-ER contact sites and peroxisomes). At these hotspots, RIG-I molecules interact with mitochondrial antiviral-signaling protein (MAVS), eliciting downstream signaling cascades that transcriptionally stimulate type-I interferon production and the release of pro-inflammatory cytokines (Gong *et al*., 2020; van Huizen & Gack, 2025). While this surveillance system is essential for mounting an effective immune response against viruses, its overactivation or prolonged stimulation may become detrimental, leading to autoimmunity or sterile inflammation in cells harbouring inherited mitochondrial lesions, as observed in patients and in experimental models of mitochondrial diseases (Kang *et al*, 2024; Peruzzotti-Jametti *et al*, 2024a; Warren *et al*, 2023; Wischhof *et al*, 2024). From an evolutionary perspective, the activation of the RIG-I pathway may represent an additional checkpoint to sense stress-induced damages that can amplify systemic immune response to viruses. While higher organisms possess several molecular recognition strategies that probably evolved under selective pressure from a wide array of pathogens, lower organisms have a much simpler antiviral immunity (Iwama & Moran, 2023). For instance, *Caenorhabditis elegans* lacks the canonical interferon pathway and its antiviral defenses rely entirely on RNA interference (RNAi), a post-transcriptional gene-silencing mechanism that recognizes and promotes the degradation of invading viral genetic material (Chen & Hur, 2022; Seroussi *et al*, 2022; Yan & Lu, 2025). With mechanisms broadly similar to mammalian RIG-I, the *C. elegans* homolog Dicer-related helicase DRH-1 recognizes double-stranded RNA (dsRNA) produced during viral replication and acts as an adaptor to induce the activity of the ribonuclease enzyme Dicer (DCR-1). The subsequent biogenesis of primary viral small interfering RNAs (siRNAs) and their loading onto Argonaute-containing RNA-induced silencing complexes (RISC) promote the degradation of complementary RNA molecules to inhibit viral replication (Iwama & Moran, 2023; Yan & Lu, 2025). To fine-tune siRNA amplification, *C. elegans* employs feedback mechanisms that are dependent on helicase ERI-6/7, which regulates the formation of secondary siRNA and the establishment of heterochromatic domains (Duchaine *et al*, 2006; Fields & Kennedy, 2019; Fischer *et al*, 2008; Fischer *et al*, 2011; Fischer & Ruvkun, 2020; Mao *et al*, 2015; Newman *et al*, 2018; Rogers & Phillips, 2020). Interestingly, in cells carrying mitochondrial lesions, DRH-1, a functional homolog of mammalian RIG-I, responds to mitochondria-derived signals or mitochondria-induced stress, activating the siRNA pathway and profoundly influencing *C. elegans* survival (Ashe *et al*, 2013; Mao *et al*, 2020; Seetharaman *et al*, 2025). Downstream DRH-1, activation of the decapping exonuclease EOL-1 and its relocalization to sites proximal to mitochondria regulate RNA surveillance (Clemens *et al*, 2026; Ghosh & Singh, 2026; Mao *et al*., 2020; Mao *et al*, 2022), facilitating the recognition, processing and clearance of RNA species in response to mitochondrial perturbations and triggering systemic antiviral RNA silencing pathway. Along with other DXO homologues (e.g., Y47H10A.5/4/3 and M01G12.7/9/14), EOL-1 has also emerged as a key effector of RNA quality-control pathway linked to RNA cap modifications. Loss of the methyltransferase CMTR-1 leads to a reduction in cap-adjacent 2’-O-ribose methylation (cOME) of the first two transcribed nucleotides, resulting in EOL-1-dependent transcriptome remodeling and activation of the intracellular pathogen response (IPR) (Clemens *et al*., 2026). These findings suggest that EOL-1 functions at the intersection of antiviral defence, RNA surveillance and cellular stress response pathways. Consistently, *drh-1* and *eol-1 loss-of-function (lof)* alleles inhibit the lifespan extension of mitochondrial mutants (Mao *et al*., 2020), further suggesting that the siRNA-mediated viral response contributes to longevity pathways. While the evolutionary benefits of coupling mitochondrial surveillance to immune response pathways are increasingly evident, less is known about how cells engage transcriptional mechanisms that promote protection, repair and recovery following damage or infections.

Various forms of mitochondrial perturbations are associated with aging and age-related disorders (Keshavarz *et al*, 2023; Lopez-Otin *et al*, 2023), including neurodegenerative diseases (Bano *et al*, 2023; Henrich *et al*, 2023; Zeviani & Viscomi, 2022). The progressive decline in mitochondrial energy production can be often accompanied by increased ROS production, generation of metabolic derivatives from tricarboxylic acid cycle (TCA) intermediates (e.g., 2-hydroxyglutarate from alpha-ketoglutarate) and release of nucleic acids, which can further accelerate intracellular damage, proteotoxicity and chronic inflammation. However, mitochondrial dysfunction does not invariably have detrimental consequences, as shown in several experimental models. Under certain conditions, mild oxidative stress or partial inhibition of mitochondrial bioenergetics can promote longevity in invertebrates such as *C. elegans* (Dillin *et al*, 2002; Feng *et al*, 2001; Rea *et al*, 2007; Rossignol *et al*, 2003). This intriguing phenomenon, generally referred to as “mitohormesis” (Cheng *et al*, 2023; Yun & Finkel, 2014), illustrates how the cellular response to mitochondrial stress can determine whether a perturbation is ultimately detrimental or adaptive. Rather than simply reflecting mitochondrial damage, mild stress can activate transcriptionally regulated pathways that induce long-lasting beneficial protective adaptations. These pathways promote metabolic reprogramming, antioxidant defence, detoxification, immune surveillance, organelle quality control, and proteostasis (Cheng *et al*., 2023; Finkel, 2015). Importantly, these pathways do not operate in isolation, but are intricately intertwined, forming a broader stress-signaling network that coordinates quality control and damage repair, ultimately ensuring homeostasis in stressed cells. The balance between mitochondrial damage and these adaptive responses therefore determines the physiological consequences of mitochondrial perturbations. Both transient and chronic mitochondrial OXPHOS inhibition can generate systemic signals that converge on interconnected networks of molecular effectors, leading to diverse outcomes at the organismal level and ranging from disease to increased longevity. These molecular and phenotypic outcomes depend, at least in part, on the organism’s capacity to build up effective protective responses that restore cellular homeostasis in a constantly changing environment (Bar-Ziv *et al*, 2020; Cheng *et al*., 2023; Lima *et al*, 2022). This principle is particularly relevant to *C. elegans*, whose mitochondria operate in the context of continuous exposure to microbe-derived factors. As the animal feeds on microorganisms, it must discriminate between commensal food sources and potentially harmful pathogens capable of invading tissues or releasing toxins that can perturb cellular homeostasis (Ghosh & Singh, 2026). In such ecological settings, mitochondrial stress may be a fast cue for initiating protective programs that ensure environmental adaptation as well as defensive mechanisms. Given the central role of mitochondria in metabolism and intracellular signaling, uncovering mechanisms that mitigate defects in energy production could reveal powerful avenues for disease intervention. In the context of longevity, we and others have demonstrated that mitochondria-derived signals can promote longevity by stimulating chromatin remodeling (Jackson *et al*, 2022; Matilainen *et al*, 2017; Merkwirth *et al*, 2016; Piazzesi *et al*, 2016; Piazzesi *et al*, 2022a; Tian *et al*, 2016). In particular, we showed that replication-independent (RI) histone variant H3.3 turnover is critical for the lifespan extension of Complex I deficient *nuo-6* mutants (Piazzesi *et al*., 2016; Piazzesi *et al*, 2022b). From these lines of evidence, we sought to determine which posttranslational modifications (PTMs) contribute to *nuo-6* longevity and engineered *C. elegans* strains expressing histone H3.3 variants that could not be post-translationally modified. Here, we demonstrate that H3.3K36 methylation plays a key role in regulating mitochondria-dependent innate immune responses and stress-response adaptation in Complex I deficient nematodes, while it does not influence the longevity of the Complex III mutant *isp-1(qm150)*. Furthermore, we show that full engagement of the siRNA pathway by exogenous dsRNAs rescues the molecular signatures and lifespan defects caused by H3.3K36M expression in Complex I mutant nematodes. Together, our findings elucidate the important contribution of mitochondria-derived signals that converge on H3.3K36 to modulate longevity and innate immunity of a subset of mitochondrial mutant *C. elegans*, further advancing our understanding of the heterogenous phenotypes associated with defective mitochondrial bioenergetics.

## Results

### H3.3K36M shortens the lifespan of Complex I deficient mutants

To study the contribution of histone H3.3 PTM variants to longevity pathways, we sought to generate lysine-to-methionine mutations that negatively affect methyltransferases and cause progressive reduction of nucleosomal histone H3 methylation (Herz *et al*, 2014). We began our investigation by targeting lysine residues at positions 4, 9, 23, 27, 36, and 79 (Figure 1A), since they are conserved key amino acids that undergo extensive PTMs and play critical roles in epigenetics (Allis & Jenuwein, 2016; Maze *et al*, 2014). To have a milder impact on the chromatin landscape and enable the resolution of local, rather than broader genome-wide changes, we mutated only one of the genes expressing H3.3 (Figure 1B) (Ooi *et al*, 2006). Using a CRISPR/Cas9 method, we were able to obtain three independent lines expressing *his-71[K23M]*, *his-71[K36M]* and *his-71[K79M]*, to which we added a previous model expressing *his-72[K27M]* (Delaney *et al*, 2019) (Figure 1A). Compared to wild-type (N2) animals, *his-71[K23M]* mutants had a tendency to live a few days longer, whereas *his-72[K27M]* mutants consistently exhibited a significantly shorter median lifespan (Figure 1C-D and Supplementary table ST1). Both *his-71[K36M]* and *his-71[K79M]* mutants showed lifespans that were similar to wt (Figure 1E-F and Supplementary table ST1). Next, we tested whether these H3.3 PTM variants could influence mitochondria-dependent lifespan extending signals by using Complex I deficient *nuo-6/NDUFB4* mutants (Gioran *et al*, 2014; Gioran *et al*, 2019; Jackson *et al*., 2022; Piazzesi *et al*., 2016; Yang & Hekimi, 2010). We found that both *his-72[K27M]* and *his-71[K36M]* fully abrogated the lifespan extension of *nuo-6(qm200)* mutants, resulting in a median lifespan comparable to that of wt animals (Figure 1G-K and Supplementary table ST1). To establish a framework for mechanistic studies, and given the confounding developmental defects associated with *his-72[K27M]* (Delaney *et al*., 2019), we focused on H3.3K36M as our primary model mutation. Since our goal was to dissect H3.3-dependent longevity pathways, we tested first whether the resulting effects were shared by other long-lived mutants. We started with *wah-1/AIFM1* mutant nematodes, a model in which the expression of a pathogenic apoptosis inducing factor (AIF) variant alters the import of mitochondrial precursors, leading to defective Complex I biogenesis and OXPHOS impairment (Mondal *et al*, 2025; Troulinaki *et al*, 2018; Wischhof *et al*, 2018; Wischhof *et al*, 2022) (Figure 1L). As in *nuo-6* mutants, H3.3K36M expression shortened the lifespan of hypomorphic *wah-1* mutants (Figure 1M and Supplementary table ST1). Next, we examined *micu-1(bon20)* mutants, which lack the mitochondrial calcium uptake protein MICU-1 and display reduced OXPHOS (Jackson *et al*., 2022). In this background, *his-71[K36M]* also inhibited *C. elegans* lifespan (Supplementary figure S1A-B and Supplementary table ST1). Remarkably, expression of H3.3K36M in Complex III deficient *isp-1/UQCRFS1* mutants had no effect on lifespan (Figure 1G, 1N and Supplementary table ST1), suggesting that distinct mitochondrial lesions may require different epigenetic processes to drive pro-longevity transcriptional programs.

**Figure 1.**
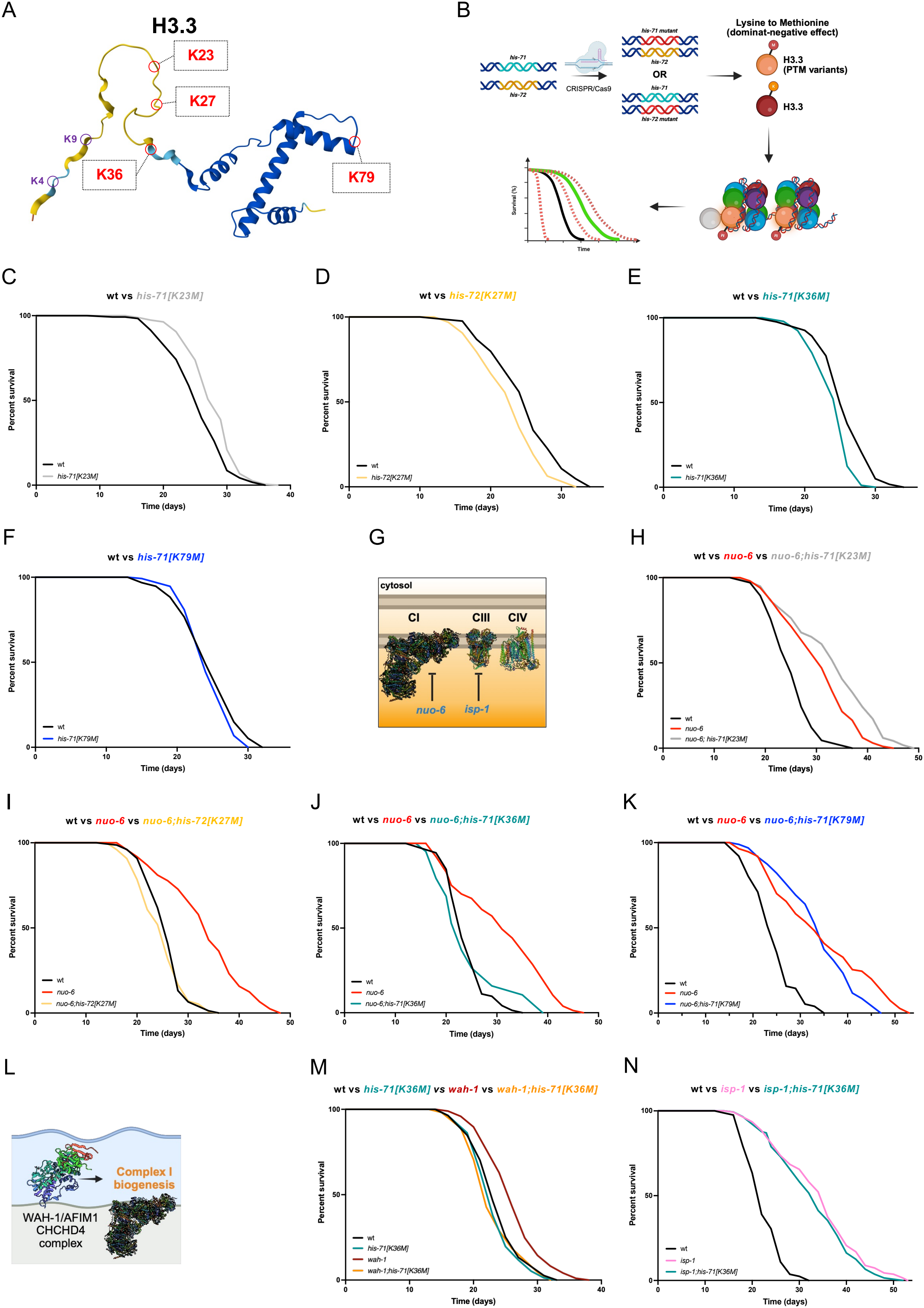
H3.3K36M expression shortens the longevity of Complex I mutant *C. elegans*. (A) AlphaFold-predicted structure of H3.3. Lysine (K) residues at positions 4, 9, 23, 27, 36, and 79 are indicated. Lysine residues for which K-to-M mutations were successfully obtained are highlighted in dashed rectangles. K4M and K9M mutants (shown in violet) were not obtained. (B) Schematic representation of CRISPR/Cas9 gene editing. Created in BioRender. Bano, D. (2027). Strains carrying a mutation in either *his-71* (K23M, K36M, K79M) or *his-72* (K27M) were used to assess animal survival. (C-F) Representative lifespan assay at 20°C of wt (N2) compared with (C) *his-71(bon99[K23M])*, (D) *his-72(uge40[K27M])*, (E) *his-71(bon54[K36M])*, and (F) *his-71(bon98[K79M])*. (G) Simplified scheme of the respiratory complexes showing the indicated *nuo-6* and *isp-1* manipulations inhibiting Complex I (CI) and Complex III (CIII), respectively. Created in BioRender. Bano, D. (2027). (H-K) Survival analysis of *nuo-6(qm200)* nematodes expressing individual H3.3PTM variants. Both H3.3K27M and H3.3K36M inhibit the lifespan extension of Complex I mutant *nuo-6(qm200)*. (L) Simplified scheme of WAH-1/AIFM1’s role in CI biogenesis. Expression of a pathogenic WAH-1/AIFM1 variant affects the binding of CHCHD4 within the intermembrane space. As result, CHCHD4 activity is reduced, causing aberrant oxidative folding of several mitochondrial precursors, including CI subunits. Created in BioRender. Bano, D. (2027). (M) Representative lifespan assay at 20°C of wt (N2) compared to *his-71(bon54[K36M])*, *wah-1(bon89)* and *wah-1(bon89);his-71(bon54[K36M])* mutant animals. (N) Lifespan assay of wt (N2), *isp-1(qm150)*, and *isp-1(qm150);his-71(bon54[K36M])* at 20°C.

To assess whether the effects of H3.3K36M extended beyond mitochondrial perturbations, we next analysed insulin/IGF-1 deficient *daf-2(e1370)* and germline deficient *glp-1(bn18)* (Supplementary figure S1C, S1E) as in our prior study (Piazzesi *et al*., 2016). We found that *his-71[K36M]* expression consistently reduced the lifespan of both *daf-2* (∼7 days) and *glp-1* (∼2 days, at 25°C) mutant nematodes (Supplementary figure S1D, S1F and Supplementary table ST1). Taken together, expression of H3.3K36M from a single *H3.3* allele is sufficient to inhibit many lifespan-extending signals, with the notable exception of Complex III deficient animals.

H3.3K36M potentiates innate immune response in *nuo-6(qm200) C. elegans*

We directed our attention toward identifying downstream consequences of *his-71[K36M]* expression. Having genetically introduced a cassette encoding an HA tag into the endogenous locus of *his-71* in both wt and *his-71(bon54[K36M])* mutant strains (Figure 2A), we confirmed the expression levels of HIS-71::HA and HIS-71K36M::HA (Figure 2B-C). We then assessed the impact of H3.3K36M expression on the chromatin landscape by performing quantitative proteomic analysis of histone PTMs in *nuo-6(qm200)* single and *nuo-6(qm200);his-71(bon54[K36M])* double mutants. Comparative analysis of the two strains revealed a small subset of histone PTMs exhibiting modest differences in abundance (Figure 2D), suggesting that the expression of H3.3K36M does not induce widespread alterations in the global histone PTM landscape in the context of Complex I dysfunction.

**Figure 2.**
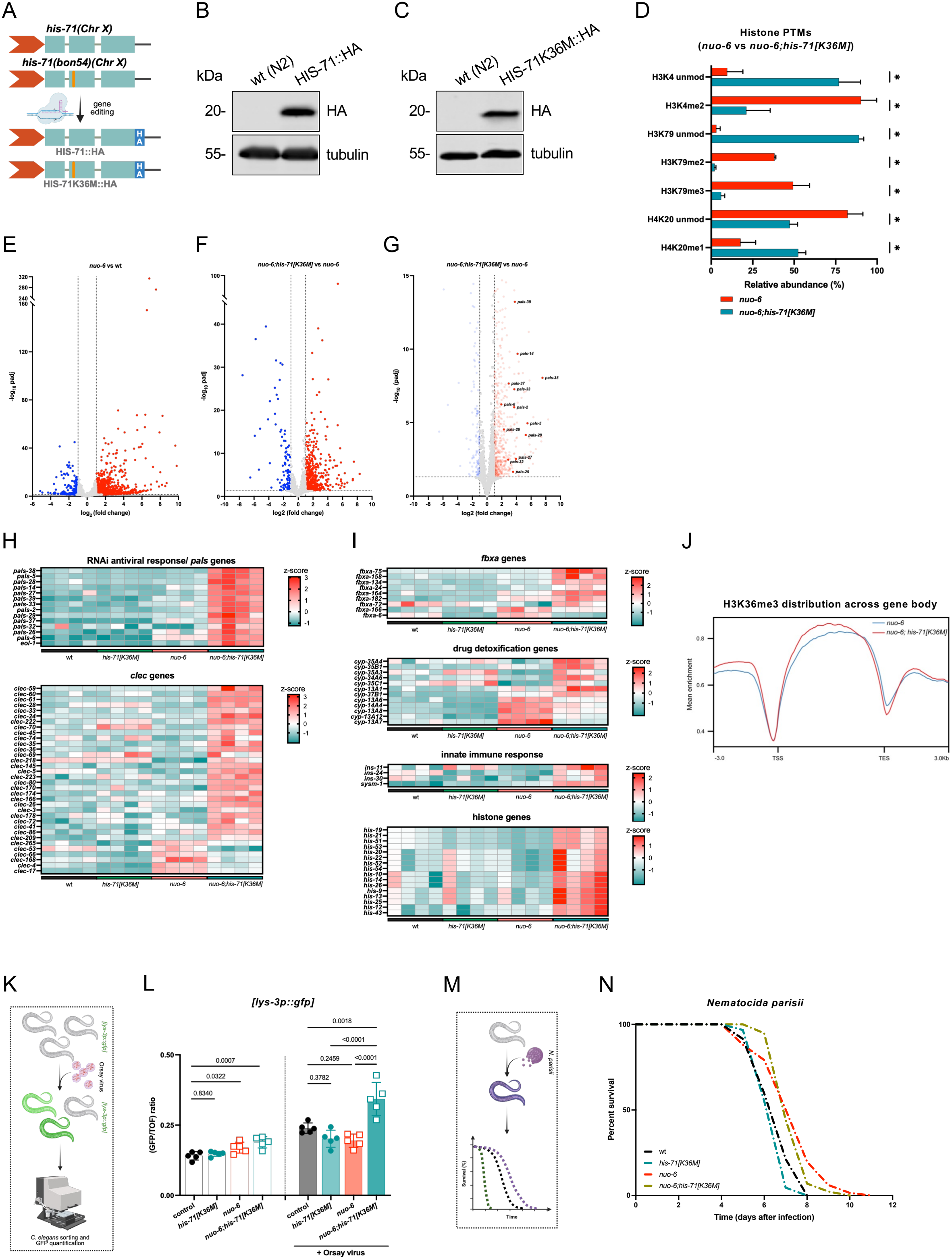
H3.3K36M expression elicits an inflammatory state in *nuo-6* mutant *C. elegans*. (A) Scheme showing the wt and mutated *his-71* genes on Chromosome X. Using a CRISPR/Cas9-mediated genome editing method, a cassette encoding an HA tag was inserted immediately upstream of the stop codon. The resulting proteins are indicated. Created in BioRender. Bano, D. (2027). (B-C) Western blots show the expression of HIS-71::HA and HIS-71[K36M]::HA. HA antibody only recognizes bands in the strains expressing mutated *his-71* alleles (tubulin as a loading control). (D) Bar plot relative to spectrometry-based proteomic analysis of global histone PTMs in *nuo-6(qm200)* vs *nuo-6(qm200);his-71(bon54[K36M]).* Relative peptide abundances reveal PTM changes at the indicated sites (n biological replicates= 3, mean±SEM, Welch’s t-test, *p< 0.05). Abbreviations: unmod= unmodification; Kme1= lysine monomethylation; Kme2= lysine dimethylation; Kme3=lysine trimethylation. (E) Volcano plot of *nuo-6(qm200)* vs wt (N2). Differentially expressed genes were filtered based on |log_2_ (fold change) | > 1 and adjusted p-value (*padj*) < 0.05. Red and blue dots indicate up- and down-regulated genes, respectively. (F-G) Volcano plots of *nuo-6(qm200);his-71(bon54[K36M])* vs *nuo-6(qm200)*. In (G), zoomed-in views of the volcano plot in 2F. (H-I) Heatmaps report the transcriptional changes in the indicated four genotypes for (H) antiviral response/*pals* and *clec* genes and (I) *fbxa*, drug detoxification, innate immune response and histone genes. Gene expression values were log-transformed and row-scaled to Z-scores. The color gradient represents relative expression levels, with red indicating upregulation and green indicating downregulation. (J) Chromatin immunoprecipitation (ChIP) coupled to DNA sequencing (seq) experiment. Pull-down was performed with an antibody against H3K36me3. The metagene plot reports the distribution of H3K36me3 ChIP-seq signal across the gene body in *nuo-6(qm200)* (blue line) vs *nuo-6(qm200);his-71(bon54[K36M])* (red line) animals. Transcription start site (TSS) and transcription end site (TES) are indicated. (K) Schematic summary of the experiment. Synchronized L1 larvae carrying the *mjIs228[lys-3::gfp]* transgene were exposed to Orsay virus, then washed and transferred to freshly seeded OP50 plates. At adulthood, nematodes were sorted and GFP expression assessed. Created in BioRender. Bano, D. (2027). (L) Orsay virus infection analysis in *mjIs228[lys-3::gfp]*, *his-71(bon54[K36M]);mjIs228[lys-3::gfp]*, *nuo-6(qm200);mjIs228[lys-3::gfp]*, and *nuo-6(qm200);his-71(bon54[K36M]);mjIs228[lys-3::gfp]* animals. The bar plot shows the mean GFP/TOF ratio (n biological replicates= 5, mean±SEM, ordinary one-way ANOVA with Dunnett’s multiple comparisons test). (M) Schematic summary of the experiment with *Nematocida parisii (ERTm1)*. Nematodes were synchronized and cultured on OP50-1 at 20℃ until L4 larval stage. L4 larvae were then selected and infected with *N. parisii* at 20℃ for 2 days, then maintained in OP50-1 thereafter at 20℃. Created in BioRender. Bano, D. (2027). (N) Representative lifespan assay of wt (N2), *his-71(bon54[K36M])*, *nuo-6(qm200)* and *nuo-6(qm200);his-71(bon54[K36M])* infected with *N. Parisii* at 20℃.

To investigate the transcriptional outcomes associated with these chromatin changes, we next performed transcriptome analyses of our mutants. In comparison to wt animals, *his-71(bon54)* mutant animals showed 266 differentially expressed genes (DEGs), with no predominant Gene Ontology (GO) term enrichment (Supplementary figure S2A-C). Consistent with previous evidence (Cheng *et al*., 2023; Finkel, 2015; Piazzesi *et al*., 2016), RNA-sequencing analysis of *nuo-6(qm200)* and wt animals identified many more (1318) differentially regulated genes (Figure 2E and Supplementary figure S2D-G), several of which were associated with immune surveillance (Lazetic *et al*, 2023; Mao *et al*., 2020; Reddy *et al*, 2019; Tse-Kang *et al*, 2025b). In addition to genes of the *pals* family (Lazetic *et al*., 2023; Tse-Kang *et al*, 2025a), we observed differential expression of F-box proteins (*fbxa*), detoxification and innate immune response (e.g., *cyp* family), and C-type lectin-like domain/CLEC family genes (Figure 2H-I and Supplementary figure S2D-G), some of which function as pattern-recognition receptors and antimicrobial effectors during infection (Tse-Kang *et al*., 2025b). Notably, *nuo-6(qm200);his-71(bon54[K36M])* double mutants exhibited 611 DEGs relative to *nuo-6(qm200)* single mutant animals (Figure 2F-G), with *eol-1* and *pals* genes showing the strongest and most pronounced upregulation among immune-related transcripts (Figure 2G-H). The double mutants also showed increased expression of numerous *fbxa* genes, C-type lectin-like domain/CLEC family members, *cyp* genes and regulators associated with the innate immune response (e.g., *sysm-1*) (Figure 2G-I). Together, these transcriptional changes suggest that H3.3K36M expression further enhances the activation of genes associated with inflammatory and immune responses in *nuo-6* mutants.

To elucidate genome-wide distribution of H3K36me3, we performed chromatin immunoprecipitation followed by sequencing (ChIP-seq) and found that expression of H3.3K36M had subtle, although significant, effects on the genomic distribution of H3K36me3-enriched regions (Figure 2J and Supplementary figure S2H-I). Interestingly, among the most differentially H3K36me3-enriched peaks, we observed several genes involved in the innate immune response. For some genes, H3K36me3 enrichment across the scaled gene body correlated with changes in mRNA expression (Supplementary figure S2H-J). Among the most prominent dysregulated genes having either H3K36me3 enrichment or loss, we found reactive oxygen species modulator homolog *romo-1* (involved in ROS signaling), mitochondrial unfolded protein response (UPR^mt^) regulator *dve-*1, oxidative stress susceptible factor *osg-1*, beta-catenin/armadillo related *bar-1*, and *cyp-33A1* (Supplementary figure S2J). KEGG analysis of genes associated with H3K36me3 loss revealed alterations in intracellular signaling pathways, including the WNT signaling pathway (Supplementary figure S2J-K). Taken together, these data suggest that H3.3K36M deposition alters the transcriptional regulation of stress-response pathways and signaling networks in Complex I mutant *nuo-6* animals.

To determine whether this chronic inflammatory-like state compromised the nematode’s response to pathogens, we used strains expressing *[lys-3p::gfp]* transgene as a reliable marker activated upon exposure to Orsay virus (Le Pen *et al*, 2018) (Figure 2K). Population-based analyses showed that *nuo-6(qm200);his-71(bon54[K36M])* mutants had higher GFP expression levels compared to *nuo-6(qm200)* when exposed to Orsay virus (Figure 2L). At least in young animals, these data suggest that H3.3K36M expression modulates the antiviral transcriptional response in Complex I mutant animals, resulting in a stronger induction of pathogen-responsive transcriptional output rather than a suppressed one. We further assessed the response to the microsporidian *Nematocida parisii*, a pathogen previously reported to compromise *C. elegans* survival (Lazetic *et al*., 2023). We observed no obvious survival differences when *nuo-6(qm200)* and *nuo-6(qm200);his-71(bon54[K36M])* were exposed to *Nematocida parisii* (Figure 2M-N and Supplementary table ST1). Together, these data indicate that H3.3K36M expression does not compromise the immune responses of Complex I mutant *nuo-6* animals upon exposure to pathogens.

### H3.3K36 methylation links mitochondrial bioenergetics to antiviral response

Mitochondrial dysfunction activates DRH-1 to stimulate an antiviral-like RNAi response that promotes longevity (Mao *et al*., 2020, 2022) (Figure 3A). Based on these considerations, we generated strains carrying either *drh-1(lof)* or *eri-6(lof)*. While both DRH-1 and ERI-6 deficiency shortened the lifespan of *nuo-6* mutants, no additive effects were observed in *nuo-6;his-71[K36M]* double mutants (Figure 3B-C and Supplementary table ST1), suggesting that DRH-1 signaling may act in the same pathway as H3.3K36M-associated responses. Given that DRH-1 activity promotes *eol-1* expression and that EOL-1 and its relocalization to mitochondria facilitate DRH-1-dependent RNA surveillance (Mao *et al*., 2020, 2022) (Figure 3D), we decided to revisit our transcriptome data. Compared with *nuo-6* mutants, *nuo-6;his-71[K36M]* double mutants showed significant downregulation of *cmtr-1* and strong upregulation of *eol-1*, *Y47H10A.3* and *Y47H10A.5* (Figure 3E), potentially implicating hypomethylated RNAs in this response. Lifespan assays showed that *eol-1(lof)* did not affect the survival of *nuo-6(qm200);his-71(bon54[K36M])* mutants (Figure 3F and Supplementary table ST1), further supporting our previous conclusions regarding DRH-1 signaling. Unexpectedly, *nuo-6;eol-1* mutants had severe germline defects, with adult animals laying only a few eggs under standard culture conditions (OP50 bacteria, 20 °C) (Figure 3G). Remarkably, expression of H3.3K36M fully rescued this phenotype (Figure 3G), further implicating an interplay between EOL-1-dependent signaling and chromatin remodeling mediated by H3.3K36 PTMs. Since it remains a matter of debate whether mitochondria-derived RNAs can form dsRNAs in *C. elegans* (Blumberg *et al*, 2017; Mao *et al*., 2020; Sohn *et al*, 2026), we therefore performed a dot blot assay using a previously validated antibody (Sohn *et al*., 2026). Clear signals were detected in membranes loaded with RNAs extracted from cultured cells and from *E. coli* expressing dsRNAs. In contrast, no signals were detected in controls or in dsRNA-fed *C. elegans* (Supplementary figure S3A-C), suggesting that dsRNA species were not highly expressed in nematodes under the conditions tested.

**Figure 3.**
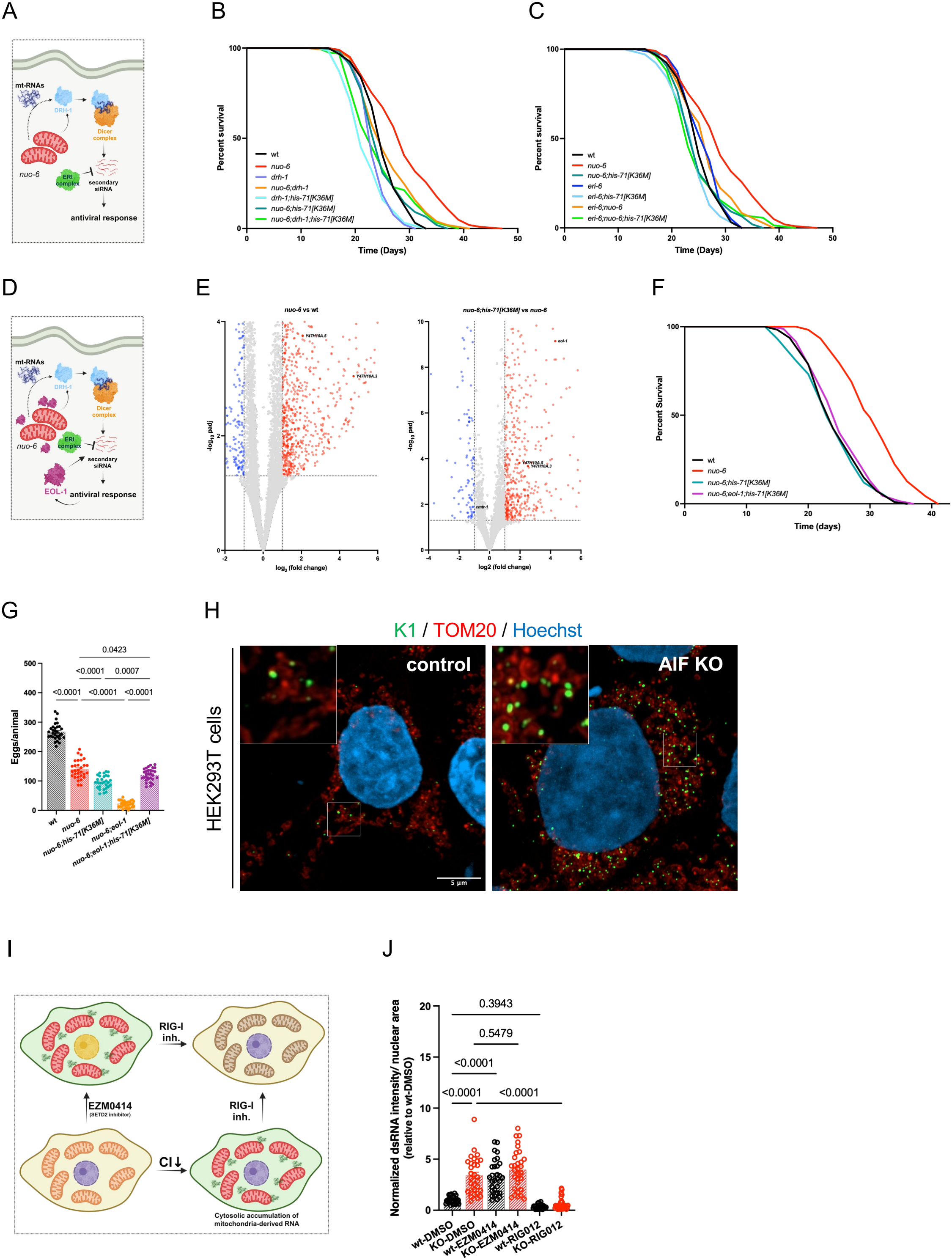
H3K36 methylation links Complex I dysfunction to antiviral response. (A) Schematic representation of DRH-1/Dicer complex activation by mitochondrial dysfunction. The generation of secondary siRNA depends on the ERI complex and contributes to the regulation of the antiviral response. It remains unclear whether mitochondria-derived nucleic acids may influence DRH-1. Created in BioRender. Bano, D. (2027). (B) Representative lifespan assay of wt (N2) and mutant nematodes grown on control RNAi bacteria (OP50). Survival curves are color-coded according to genotypes, as indicated below the graph. The data reported here and in Figure 4D, 5J were derived from the same experiments. Graphs were separated for clarity. (C) Representative lifespan assay of wt (N2) and mutant nematodes. Survival curves are color-coded and the corresponding genotypes are indicated within the graph. Some of the conditions are common with Figure 3B (see Supplementary table ST1). (D) Schematic representation of the potential role of EOL-1 downstream DRH-1/Dicer complex to regulate the antiviral response. It remains still unclear at which stage EOL-1 influences the siRNA pathway. Created in BioRender. Bano, D. (2027). (E) Zoomed-in view of volcano plots comparing the transcriptional profiles of *nuo-6(qm200)* vs wt (left panel) and *nuo-6(qm200;his-71[bon54[K36M])* to *nuo-6(qm200)* mutant animals (right panel). Highlighted genes are *cmtr-1* and *eol-1/dox*-family members, which are known regulators of RNA cOME. (F) Lifespan assay of wt (N2), *nuo-6*, *nuo-6;his-71[K36M]* and *nuo-6;eol-1;his-71[K36M]* mutant animals. The data reported here and in Figure 5K were derived from the same experiments and the two graphs were separated for clarity. (G) Egg laying assays of wt, *nuo-6*, *nuo-6;his-71[K36M]*, *nuo-6;eol-1 and nuo-6;eol-1;his-71[K36M]* nematodes (n=30, mean±SEM, ordinary one-way ANOVA, Sidak’s multiple comparison test). (H) Confocal image analysis of control and AIFM1 KO HEK293T cells stained with K1 antibody against dsRNAs (green channel). Hoechst-33342 was used to stain the nucleus (blue channel), whereas TOM20 antibody was used to stain mitochondria (red channel). (I) Schematic representation depicts the experimental paradigm in which cells were treated with SETD2 inhibitor (EZM0414, 10 µM final concentration) and RIG-I inhibitor (RIG012, 1 µM final concentration). Green puncta represent dsRNAs. Created in BioRender. Bano, D. (2027). (J) Quantification of dsRNA puncta (based on intensity) in DMSO- and compound-treated cells (n biological replicates= 3, number of cells/acquisition> 10; mean±SEM, ordinary one-way ANOVA with Tukey’s multiple comparisons test).

To explore the association between mitochondrial Complex I dysfunction, dsRNA and innate immune response, we turned to mammalian cultured cells. As in our previous studies (Bertan *et al*, 2021; Mondal *et al*., 2025; Rothemann *et al*, 2025; Wischhof *et al*., 2018; Wischhof *et al*., 2024), we employed AIF/AIFM1 knockout (KO) HEK293T cells, which exhibit strong mitochondrial Complex I dysfunction. Confocal images of cytosolic dsRNA revealed a low number of dsRNA-positive puncta in wt HEK293T cells (Figure 3H and Supplementary figure S3D). In contrast, Complex I deficient AIF KO cells exhibited a markedly increased accumulation of cytosolic dsRNA puncta. We modelled the effect of H3.3K36M on histone methylation by treating cells with low doses of EZM0414, a selective inhibitor of SET domain containing 2 (SETD2) that controls H3K36me3 levels (Alford *et al*, 2022) (Figure 3I). Treatment with EZM0414 increased dsRNA-positive puncta in wt HEK293T cells, whereas it had a less pronounced effect in AIF KO cells (Figure 3J). Notably, treatment with a RIG-I inhibitor strongly suppressed cytosolic dsRNA signals in both cells (Figure 3J), suggesting that RIG-I activity may contribute to a positive feedback loop that amplifies cytosolic dsRNA accumulation. In summary, these proof-of-principle experiments raise the possibility that inhibition of H3K36 methylation promotes the accumulation of cytosolic dsRNAs and a RIG-I-dependent stress response in mammalian cells.

### Exogenous dsRNA rescues transcriptional and lifespan defects in nuo-6;his-71[K36M]

In *C. elegans*, the siRNA pathway evolved as part of a genome surveillance system that targets retrotransposable elements and provides antiviral defences. It consists of dedicated pattern-recognition receptors and specialized molecular components that can direct either an immune response or the processing of exogenous dsRNA or endogenous non-coding RNAs (e.g., miRNAs), the latter being critical for development and growth (Iwama & Moran, 2023; Yan & Lu, 2025). Given that exogenous dsRNAs induce chromatin remodeling and transcriptional gene regulation in *C. elegans* (Dalzell *et al*, 2011; Mao *et al*., 2015; Seroussi *et al*., 2022), we reasoned that robust activation of the siRNA pathway could override the transcriptional immune response triggered by H3.3K36M expression in Complex I mutant nematodes (Figure 4A). To test this hypothesis, we employed a standard RNAi feeding protocol that promotes systemic RNAi. Because *nuo-6(qm200)* mutants showed developmental arrest when grown on bacteria expressing dsRNA against *nuo-6*, we instead used *nuo-1* RNAi (Figure 4B). This choice was based on our observations that *nuo-1* RNAi triggered the unfolded protein response (UPR^mt^, often associated with mitochondrial OXPHOS inhibition (Shpilka & Haynes, 2018)), induced longevity in wt animals, did not affect the survival of *his-71(bon54[K36M])* mutants and had no additive effect on lifespan extension in *nuo-6(qm200)* mutants (Figure 4C-D, Supplementary figure S4A and Supplementary table ST1). Consistent with our hypothesis of signal overriding, feeding nematodes with *nuo-1* dsRNA completely rescued the survival defects of *nuo-6(qm200);his-71(bon54[K36M])* double mutants (Figure 4D and Supplementary table ST1). Among the 326 DEGs between *nuo-1* silenced *nuo-6(qm200);his-71(bon54[K36M])* and *nuo-6(qm200)* animals, genes associated with the innate immune response showed a partial normalization of their transcriptional profiles (Figure 4E-F), approaching the expression levels observed in *nuo-6(qm200)* animals exposed to *nuo-1* RNAi bacteria as revealed by differential expression transition and related GO enrichment analyses (Figure 4G-I and Supplementary figure S4B). Compared to controls, *nuo-1* RNAi did not modify the expression *[lys-3p::gfp]* in *nuo-6;his-71[K36M]* mutant nematodes upon exposure to Orsay virus (Figure 4J-K), suggesting that exogenous dsRNA-mediated activation of the siRNA pathway does not alter the transcriptional response to a pathogen.

**Figure 4.**
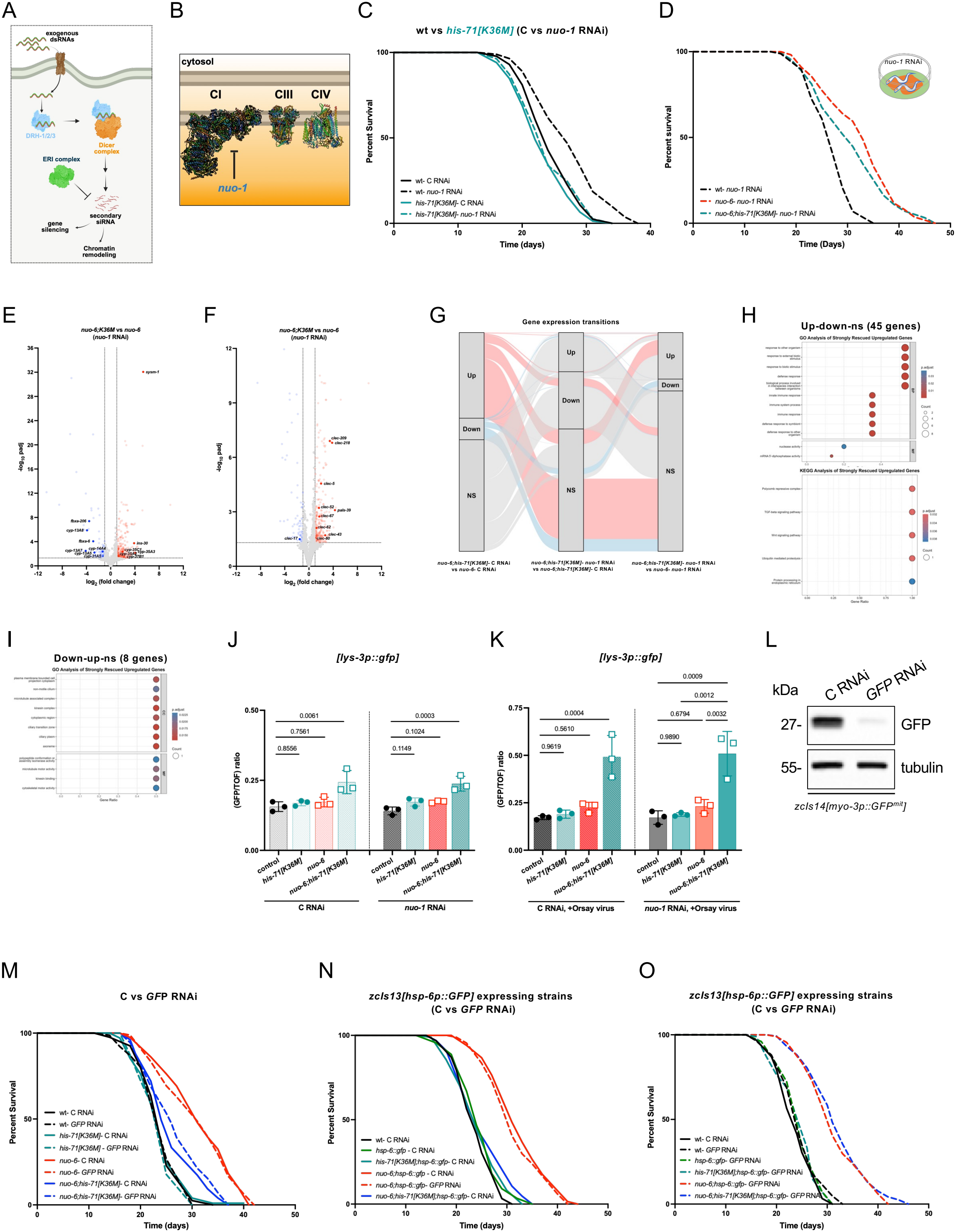
Exogenous dsRNAs override H3.3K36M effects. (A) Schematic representation summarizes the activation of the siRNA pathway in animals exposed to exogenous dsRNAs. Created in BioRender. Bano, D. (2027). (B) Simplified scheme of the ETC showing the indicated *nuo-1* manipulation inhibiting Complex I (CI). Created in BioRender. Bano, D. (2027). (C) Lifespan assay of wt (N2) and *his-71(bon54[K36M])* on control (C RNAi: solid lines) and *nuo-1* (dashed lines) RNAi bacteria. (D) Representative survival assays of animals on either control (C RNAi: solid lines) or *nuo-1* RNAi (dashed lines). Genotypes are reported underneath the curves. (E-F) Volcano plots of *nuo-6(qm200);his-71(bon54[K36M]) vs nuo-6(qm200)* on *nuo-1* RNAi. Differentially expressed genes were defined as described above. In (E), dysregulated *fbxa* genes and innate immune response genes were highlighted, whereas in (F) *clec* genes were highlighted and annotated. (G) Alluvial plot showing the proportions of upregulated, downregulated and non-significant genes across three comparisons: *nuo-6;his-71[K36M]*-C RNAi vs *nuo-6*-C RNAi (left), n*uo-6;his-71[K36M]*-*nuo-1* RNAi vs *nuo-6;his-71[K36M]*-C RNAi (middle) and *nuo-6;his-71[K36M]*-*nuo-1* RNAi vs *nuo-6*-*nuo-1* RNAi (right). Genes classified as non-significant in all three comparisons are not shown. Colours are linked to the gene expression categories defined in the left panel and are maintained across comparisons. (H) GO and KEGG enrichment analyses of upregulated genes in *nuo-6;his-71[K36M]*-C RNAi vs *nuo-6*-C RNAi whose expression was rescued, as defined by the analysis in Figure 4G. (I) GO enrichment analysis of genes downregulated in *nuo-6;his-71[K36M]*-C RNAi vs *nuo-6*-C RNAi that showed rescued expression in the analysis presented in Figure 4G. (J-K) Population-based measurements of time-of-flight (TOF), extinction, and GFP fluorescence of *mjIs228[lys-3::gfp]* expressing strains by using a large-particle flow cytometer (COPAS Vision BioSorter). Animals were grown either on control (C RNAi) or *nuo-1* RNAi. Genotypes are *mjIs228[lys-3::gfp]* (indicated as control), *his-71(bon54[K36M]);mjIs228[lys-3::gfp]*, *nuo-6(qm200);mjIs228[lys-3::gfp]* and *nuo-6(qm200);his-71(bon54[K36M]);mjIs228[lys-3::gfp]*. In (K), isogenic *C. elegans* populations were exposed to Orsay virus. The bar plot shows the mean GFP/TOF ratio (n biological replicates= 3, mean±SEM, ordinary one-way ANOVA with Dunnett’s multiple comparisons test). (L) Western blot analysis of GFP signal in animals expressing *zcIs14[myo-3p::GFP^mit^]* in the body wall muscle cells. Exposure since hatching to bacteria expressing GFP dsRNA leads to reduced levels of GFP protein. (M) Representative lifespan assay of wt, *his-71(bon54[K36M])*, *nuo-6(qm200)* and *nuo-6(qm200);his-71(bon54[K36M])* grown on control (C RNAi: solid lines) and *GFP* RNAi (dashed lines). (N-O) Lifespan assay of wt animals and strains expressing *zcIs13* grown on control (C RNAi: solid lines) and *GFP* RNAi (dashed lines). Genotypes are indicated within the graphs. The data reported in Figure 4N and 4O were derived from the same experiments. The two graphs were separated for clarity.

To establish whether the observed effects could be extended to other dsRNAs and not restricted to *nuo-1* RNAi, we also used a validated dsRNA against *GFP* (Figure 4L). We found that dsRNA against *GFP* rescued the longevity of *nuo-6(qm200);his-71(bon54[K36M])* only when a *GFP* transgene was expressed (Figure 4M-O and Supplementary table ST1), likely because efficient activation of the siRNA pathway depends on the presence of a cognate mRNA target. Of note, additional RNAi clones against mitochondrial ETC subunits, such as *cco-1/cox-5b* dsRNA, had much stronger effects on *C. elegans* survival, promoting longevity of animals expressing various H3.3 PTM variants (Supplementary figure S4C-G). These effects may involve activation of the siRNA pathway but could also reflect additional pleiotropic mechanisms associated with OXPHOS impairment (in this case, Complex IV inhibition) and distinct from those triggered by Complex I inhibition.

### NRDE complex is a downstream regulator of H3.3K36M signaling in *nuo-6* mutants

Exogenous dsRNA triggers the generation of secondary siRNAs that activate the nuclear RNAi defective (NRDE) complex, resulting in chromatin remodeling (including histone H3 PTM) and modulation of RNA polymerase II elongation at target genes (Fields & Kennedy, 2019; Mao *et al*., 2015) (Figure 5A). Building on this evidence, we generated *nuo-6(qm200)* mutants carrying a *nrde-2(lof)* allele and showed that NRDE-2 deficiency phenocopied the survival defects of *nuo-6;his-71[K36M]* (Figure 5B and Supplementary table ST1). Compared to *nuo-6(qm200) C. elegans*, *nuo-6;nrde-2* double mutants exhibited 537 up- and 426 down-regulated genes, including several *clec* and *pals* genes with increased expression (Figure 5C-D). Notably, collagen genes were markedly overrepresented among the most highly upregulated genes (Supplementary figure S5A), potentially reflecting alterations in molting or developmental timing. Furthermore, NRDE-2 deficiency partially, but not completely, inhibited the upregulation of *pals* genes in *nuo-6;his-71[K36M]* mutants, while other genes associated with an immune response (e.g., *clec* and *fbxa* genes) remained unaffected (Figure 5D-E), suggesting that under control conditions, H3.3K36M expression may have a dominant effect on gene transcription. Prompted by these observations, we decided to expose NRDE-2 deficient animals to exogenous dsRNA. On *nuo-1* RNAi, *nuo-6;nrde-2*;*his-71[K36M]* triple mutants had a lifespan shorter than *nuo-6* mutants and comparable to *nuo-6;nrde-2* double mutant animals (Figure 5F and Supplementary table ST1). Since it is known that *nrde-2(lof)* attenuates the silencing effect of exogenous dsRNA (Guang *et al*, 2010; Mao *et al*., 2015) (Supplementary figure S4B and Supplementary table ST1), our interpretation is that *nuo-1* RNAi overrides H3.3K36M-dependent signals by engaging the siRNA pathway, including the downstream NRDE complex. Consistent with this view, while NRDE-2 deficiency enhanced the immune signatures in *nuo-6* mutant animals on control bacteria (Figure 5E), it blunted the transcriptional differences between *nuo-6;nrde-2*;*his-71[K36M]* and *nuo-6;nrde-2* grown on *nuo-1* RNAi (Figure 5G-I). As expected, loss of DRH-1 affected neither the survival of *nuo-6* nor of *nuo-6;his-71[K36M]* mutant animals fed with *nuo-1* RNAi (Figure 5J and Supplementary table ST1), possibly because DRH-2 and DRH-3 can compensate for DRH-1 loss as critical regulators of systemic RNAi (Guo *et al*, 2013). Likewise, EOL-1 was completely dispensable for the signals triggered by H3.3K36M expression in *nuo-6* mutant animals grown on *nuo-1* RNAi bacteria (Figure 5K and Supplementary table ST1). Taken together, activation of the siRNA by exogenous dsRNAs bypasses H3.3K36M-dependent inflammatory signals (Figure 5L), including those under the control of DRH-1 and its downstream effector EOL-1.

**Figure 5.**
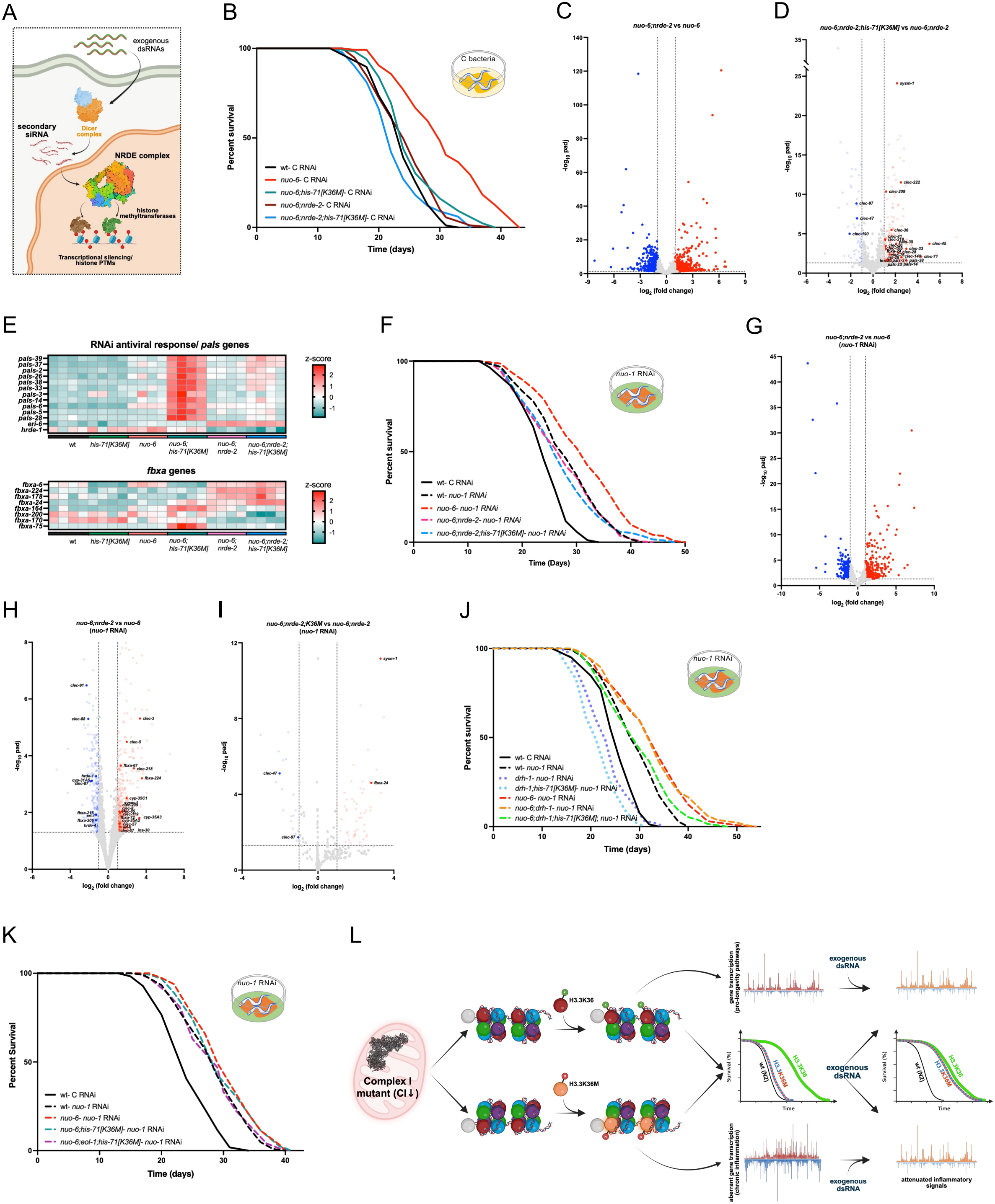
NRDE complex is required to mediate the rescue effects of exogenous dsRNAs. (A) Scheme describes the nuclear RNAi-defective (NRDE) pathway. Secondary siRNAs activate the NRDE complex, which in turn promotes histone PTMs. Created in BioRender. Bano, D. (2027). (B) Representative lifespan assay compares the survival of wt (N2) to *nuo-6(qm200)*, *nuo-6(qm200);his-71(bon54[K36M])*, *nuo-6(qm200);nrde-2(gg91)* and *nuo-6(qm200);nrde-2(gg91);his-71(bon54[K36M])*. Animals were grown on control RNAi bacteria since hatching. The data reported here and in Figure 5F were derived from the same experiments; the two graphs were separated for clarity. (C) Volcano plot of *nuo-6(qm200);nrde-2(gg91)* vs *nuo-6(qm200)* on control RNAi. Differentially expressed genes were defined by thresholds of |log_2_ (fold change) | > 1 and adjusted p-value (*padj*) < 0.05. Up- and down-regulated genes are indicated in red and blue, respectively. (D) Volcano plot of *nuo-6(qm200);nrde-2(gg91);his-71(bon54[K36M])* vs *nuo-6(qm200);nrde-2(gg91)* animals grown on control RNAi bacteria. The thresholds were as described above. Innate immune response genes are indicated. (E) Heatmaps illustrate dysregulated gene expression in *nuo-6(qm200);nrde-2(gg91);his-71(bon54[K36M])* vs *nuo-6(qm200);his-71(bon54[K36M])* on control RNAi bacteria. Expression values were log-transformed and row-scaled to obtain Z-scores. Red indicates upregulation, and blue indicates downregulation. (F) Representative lifespan assay of wt (N2), *nuo-6(qm200)*, *nuo-6(qm200);his-71(bon54[K36M])*, *nuo-6(qm200);nrde-2(gg91)*, *nuo-6(qm200);nrde-2(gg91);his-71(bon54[K36M])* on control (C RNAi: solid line) or *nuo-1* RNAi (dashed lines) bacteria. (G) Volcano plots compare the transcriptional profiles of *nuo-6(qm200);nrde-2(gg91)* to *nuo-6(qm200)* animals grown on *nuo-1* RNAi bacteria. Filtering conditions were applied as described above. In (H), a zoomed-in view of (G) is provided, with highlighted *clec*, *fbxa* and drug detoxification genes. (I) Volcano plot of *nuo-6(qm200);nrde-2(gg91);his-71(bon54[K36M])* vs *nuo-6(qm200);nrde-2(gg91)* grown on *nuo-1* RNAi bacteria. Filtering was performed as described above. Dysregulated *clec* and innate immune response genes are highlighted. (J) Representative lifespan assay of various mutant strains grown on control (C RNAi: solid lines) or *nuo-1* RNAi (dashed and dotted lines) bacteria. Color-coded lines are used to differentiate the genotypes (indicated at the bottom of the graph). (K) Lifespan assay of wt, *nuo-6*, *nuo-6;his-71[K36M]* and *nuo-6;eol-1;his-71[K36M]* grown on control (C RNAi: solid line) and *nuo-1* RNAi (dashed lines) bacteria. (L) Schematic summary of our findings. In Complex I mutant nematodes, H3.3 deposition and posttranslational modification at K36 promote transcriptional regulation of pro-longevity programs. In contrast, inhibition of H3.3K36 methylation leads to aberrant transcription of genes involved in the innate immune response, thereby suppressing lifespan extension. Exposure to exogenous dsRNA rescues the chronic inflammatory state and restores longevity. Created in BioRender. Bano, D. (2027).

## Discussion

In a constantly transforming environment, organismal survival relies on the ability to access genetic information and adjust transcriptional programs in response to metabolic stress, pathogens, and other challenges. To ensure flexibility and specificity at the same time, eukaryotic genomes have evolved a multilayered epigenetic code that includes DNA methylation, histone variants, histone posttranslational modifications, and higher-order chromatin architecture (Maeshima *et al*, 2019). By acting combinatorially, this epigenetic “alphabet” generates a context-dependent landscape that guides transcription factors and chromatin remodellers to precise genomic regions, ensuring that gene expression responds to the needs of the cells (Allis & Jenuwein, 2016; Diegmuller *et al*, 2025; Maze *et al*., 2014; Sokolova *et al*, 2023; Soshnev *et al*, 2016). Beyond enabling the same genome to produce distinct temporal transcriptional programs in different cells, this highly sophisticated language allows rapid retrieval of genetic information, fine-tuning of signaling cascades, and execution of appropriate responses that ultimately ensure cellular homeostasis and efficient responses to environmental cues.

Here we investigate the chromatin landscape underlying the transcriptional response to inherited mitochondrial Complex I inhibition, with the aim of identifying the molecular signatures and mechanisms that promote lifespan extension in *C. elegans*. Rather than perturbing the expression of multisubstrate methyltransferases or demethylases, which can exert widespread effects on chromatin during development as well as in adulthood (Merkwirth *et al*., 2016; Su *et al*, 2018; Tecle *et al*, 2025; Zhang *et al*, 2025), we focused on the contribution of posttranslational modifications at individual lysine residues. Our rationale for focusing on the RI histone variant H3.3 was that it progressively accumulates in postmitotic cells, replacing the canonical H3.1 and H3.2 over time and eventually reaching near-saturating levels in chromatin during aging (Maze *et al*, 2015; Piazzesi *et al*., 2016; Wenderski & Maze, 2016). Building on previous evidence implicating histone H3 variants in response to longevity signals (Guillermo *et al*, 2021; Merkwirth *et al*., 2016; Piazzesi *et al*., 2016; Piazzesi *et al*., 2022b; Su *et al*., 2018; Tian *et al*., 2016; Zhang *et al*., 2025; Zhou *et al*, 2026), we generated dominant negative lysine-to-methionine mutants in one of the H3.3-encoding genes. This approach selectively perturbs individual histone modifications, enabling precise control over specific chromatin changes while minimizing broader disruption of the epigenetic landscape. Among the four H3.3 PTM variants expressed constitutively across all *C. elegans* tissues, our data indicate that H3.3K23M may promote animal survival, whereas H3.3K79M does not cause any obvious phenotypes. In contrast, H3.3K27M and H3.3K36M inhibit the lifespan extension of Complex I mutant *nuo-6(qm200)* animals. Importantly, we demonstrate that partial inhibition of Complex I and Complex III does not induce lifespan extension by engaging the same epigenetic machinery, further demonstrating the multifaceted aspects of mitochondrial dysfunction (Monzel *et al*., 2023) and their potential influence in the context of aging and human diseases (Gorman *et al*, 2016; Lima *et al*., 2022; Zeviani & Viscomi, 2022). Additionally, functional perturbation experiments in Complex I deficient *nuo-6(qm200)* (as the main model system) reveal that H3.3K36M incorporation into chromatin induces profound transcriptional changes associated with enhanced innate immune surveillance, despite the modest impact on global histone PTM profiles in young animals. Based on our transcriptome analysis, viral infection and lifespan assays, we conclude that mitochondrial Complex I dysfunction can establish an epigenome that is intrinsically poised for a stronger antiviral response. While this state may enhance short-term protection, it could also render cells more susceptible to recurrent infections, ultimately resulting in maladaptive immune responses that are detrimental over time. Consistent with this model, phenotypic consequences may emerge from the interplay between pre-existing mitochondrial defects and extrinsic infectious stimuli. Indeed, clinical evidence from patients with mitochondrial disorders, such as those associated with mutations in the mitochondrial DNA polymerase subunit gamma (POLG), suggests that aberrant mitochondrial nucleic-acid release can disrupt early innate immune sensing, resulting in increased viral replication followed by delayed and excessive inflammatory responses. These observations highlight that the timing and magnitude of antiviral signaling, rather than simply its presence or absence, can critically influence disease outcomes and may contribute to the variable age of onset and clinical manifestations among individuals carrying pathogenic POLG variants (Kang *et al*., 2024). Along similar lines, in our *C. elegans* model, the H3.3K36M-associated epigenomic state alters the threshold or kinetics of the antiviral response, creating a cellular environment that is more susceptible to viral challenges while potentially promoting an excessive immune response that could compromise survival.

As shown in iPSC-derived astrocytes (Wischhof *et al*., 2024) and *in vivo* in mice (Peruzzotti-Jametti *et al*, 2024b), Complex I inhibition can induce transcriptional programs that enhance immune response, particularly upon repeated exposure to pro-inflammatory cytokines or pathogens. Consistent with these observations, our newly obtained findings suggest that Complex I dysfunction reshapes the epigenetic state of the cell toward a more permissive state for innate immune signaling. In this context, aberrant H3K36 methylation may represent a mechanistic link between mitochondrial Complex I dysfunction, the accumulation of dsRNAs, and activation of RIG-I pathway. Thus, mitochondrial bioenergetics may set the threshold for innate immune activation, thereby rendering cells more responsive to intracellular perturbations or exogenous inflammatory stimuli. As shown in our *C. elegans* models and in line with previous findings (Liu *et al*, 2014; Mao *et al*., 2020, 2022; Seetharaman *et al*., 2025; Xu *et al*, 2024), tight regulation of H3.3K36 PTMs is critical for the proper activation of cellular surveillance. Indeed, expression of H3.3K36M induces subtle changes of H3K36me3 that are associated with transcriptional profiles enriched in immune genes. Notably, this chronic inflammatory state is not observed in the wild-type background but becomes pronounced in animals carrying a Complex I defect, suggesting that mitochondria exert two complementary effects to trigger immune response. First, it increases histone turnover, which is required to establish the transcriptional adaptation underlying lifespan extension. Second and in parallel, it activates the DRH-1/EOL-1 immune surveillance, potentially through mitochondria-derived factors.

Several studies have shown that H3K36 methylation preserves transcriptional fidelity and gene expression during aging (Chaouch *et al*, 2021; Sen *et al*, 2015; Su *et al*., 2018; Tecle *et al*., 2025). Deposited co-transcriptionally on both canonical and RI H3 variants, H3K36me3 buffers age-dependent transcriptional drift by maintaining chromatin structure, preventing cryptic transcription, and promoting elongation and processing of mRNAs. Since H3K36me3-rich genes maintain stable expression during aging (Chaouch *et al*., 2021; Sen *et al*., 2015), it is expected that widespread loss of H3K36 methylation increases transcriptional noise and shortens lifespan (Brown *et al*, 2024; Su *et al*., 2018). In our study, both lifespan defects and the associated transcriptional response can be rescued by fully engaging the siRNA pathway through feeding nematodes with bacteria-derived dsRNA. This rescue effect depends on the NRDE complex, consistent with the ability of exogenous dsRNA to engage the NRDE pathway and induce sequence-specific chromatin modifications (e.g., H3K27me3) at targeted loci (Mao *et al*., 2015). Our hypothesis is that exogenous dsRNA may restore longevity by reversing subtle changes in H3K36me3 and attenuating the inflammatory state due to H3.3K36M expression. Based on this evidence, it would be of interest to test whether modulating H3K36 methylation or activating the NRDE pathway could similarly buffer chronic sterile inflammation in immune cells, potentially offering a strategy to mitigate inflammatory tissue damage. More broadly, our findings identify H3.3 PTMs as a molecular interface linking mitochondrial perturbations to transcriptional adaptation and immune surveillance. We propose that this axis represents a therapeutic opportunity to attenuate maladaptive responses and chronic inflammation in patients, ultimately preserving cell homeostasis and potentially alleviating disease-associated symptoms.

## Methods

### Bulk RNA-sequencing and analysis

Synchronized animals were collected on the first day of young adulthood from four biological replicates. Whole animals were dissolved in 1mL of Trizol (Invitrogen). Total RNA extraction was performed using the RNeasy Micro kit (Qiagen), following manufacturer’s instructions. The quantity and integrity of RNA were evaluated for sequencing using the HS RNA assay on a Tapestation 4200 system from Agilent. Non-stranded-specific, full transcript sequencing libraries were prepared using the Smart-seq2 protocol (Picelli *et al*, 2014). Briefly, 5 ng of total RNA were added to a buffer with 0.2% TritonX-100, protein-based RNase inhibitor, dNTPs, and oligo-dT oligonucleotides for priming the subsequent reverse transcription reaction on polyadenylated mRNA sequences. The SMART RT reaction was performed at 42°C for 90 min using commercial SuperScript II (Invitrogen) and a Template-Switching Oligo. The double-stranded DNA was generated from the cDNA template with a 16-cycle pre-amplification PCR. Subsequently, 100 pg of amplified cDNA was tagmented and enriched using the Nextera XT kit (Illumina) to construct the final sequencing libraries. Quantification of libraries was measured using the Qubit HS dsDNA assay, and the distribution of library fragment sizes was analyzed using the D1000 assay on a Tapestation 4200 system (Agilent). For *C. elegans* cultured on control RNAi, paired-end sequencing (75 cycles) was carried out on a NovaSeq 6000 System (Illumina) with a NovaSeq 6000 S1 v1.5 Reagent Kit (200 Cycles) chemistry. Animals grown on *nuo-1* RNAi were sequenced on a NovaSeq X Plus system (Illumina) with a NovaSeq X 10B Kit. Raw sequencing data were demultiplexed using bcl2fastq2 v2.20 and reads were aligned to *C. elegans* reference genome (Ensembl 109) using Kallisto v048.0. The raw RNA-sequencing data for control RNAi and *nuo-1* RNAi experiments were deposited in the Gene Expression Omnibus (GEO) database under accession codes GSE333623 and GSE333624, respectively.

### C. elegans maintenance and strains

Nematodes were cultured following standard protocols and on nematode growth media (NGM) seeded with B-type (OP50) *Escherichia coli* strain. For all experiments, animals were kept in temperature-controlled incubators. The following *C. elegans* strains were used: wild-type (N2 Bristol), BAN1 *daf-2(e1370)III*, BAN362 *micu-1(bon20)IV/nT1[qIs51](IV;V)*, BAN497 *his-71(bon99[K23M])X*, BAN435 *his-71(bon54[K36M])X*, BAN471 *his-72(uge40[K27M])III*, BAN479 *micu-1(bon20)IV/nT1[qls51](IV;V);his-71(bon54[K36M])X*, BAN493 *his-71(bon98[K79M])X*, BAN526 *wah-1(bon89)III,* BAN632 *zcIs13[hsp-6::GFP+lin-15(+)]V;his-71(bon54[K36M])X*, BAN634 *nuo-6(qm200)I;his-71(bon99[K23M])X*, BAN636 *nuo-6(qm200)I;his-72(uge40[K27M])III,* BAN635 *nuo-6(qm200)I;his-71(bon54[K36M])X*, BAN551 *nuo-6(qm200)I;his-71(bon98[K79M])X*, BAN632 *zcIs13[hsp-6::gfp]V; his-71(bon54[K36M])X*, BAN708 *isp-1(qm150)IV;his-71(bon54[K36M])X*, BAN715 *nrde-2(gg91)II;his-71(bon54[K36M])X*, BAN717 *nuo-6(qm200)I;nrde-2(gg91)II*, BAN716 *nuo-6(qm200)I;nrde-2(gg91)II;his-71(bon54[K36M])X,* BAN746 *daf-2(e1370)III;his-71(bon54[K36M])X*, BAN753 *glp-1(bn18)III;his-71(bon54[K36M])X*, BAN772 *nuo-6(qm200)I;zcIs13[hsp-6::GFP+lin-15(+)]V;his-71(bon54[K36M])X*, BAN773 *nuo-6(qm200)I;zcIs13[hsp-6::GFP+lin-15(+)]V*, BAN842 *eri-6(mg379)I;nuo-6(qm200)I*, BAN843 *eri-6(mg379)I;nuo-6(qm200)I;his-71(bon54[K36M])X*, BAN844 *nuo-6(qm200)I;drh-1(ok3495)IV*, BAN845 *nuo-6(qm200)I;drh-1(ok3495)IV;his-71(bon54[K36M])X*, BAN847 *drh-1(ok3495)IV;his-71(bon54[K36M])X*, BAN850 *eri-6(mg379)I;his-71(bon54[K36M])X*, BAN975 *mjIs228[lys-3p::gfp];his-71(bon54[K36M])X*, BAN976 *mjIs228[lys-3p::gfp];nuo-6(qm200)I*, BAN977 *mjIs228[lys-3p::gfp];nuo-6(qm200)I;his-71(bon54[K36M]X*, BAN1051 *wah-1(bon89)III;his-71(bon54[K36M])X*, BAN1052 *eol-1(fe152)V,his-71(bon54[K36M])X*, BAN1053 *nuo-6(qm200)I;eol-1(fe152)V;his-71(bon54[K36M])X,* BAN1223 *nuo-6(qm200)I;eol-1(fe152)V,* BAN1195 *his-71(bon202[his-71::HA])X,* BAN1196 *his-71(bon204[his-71(K36M)::HA])X,* CB1370 *daf-2(e1370)III*, DG2389 *glp-1(bn18)III*, ERT54 *jyIs8[pals-5p::GFP+myo-2p::mCherry]X*, GR1814 *eri-6(mg379)I*, JU1580 *C. elegans* wild isolated, MQ887 *isp-1(qm150)IV*, MQ1333 *nuo-6(qm200)I*, RB2519 *drh-1(ok3495)IV*, SJ4100 *zcIs13[hsp-6::GFP+lin-15(+)]V*,SJ4103 *zcls14[myo-3::GFP(mit)]*, SX2635 *mjIs228[lys-3p::gfp]*, YY186 *nrde-2(gg91)II*. Some strains were provided by the CGC, which is funded by NIH Office of Research Infrastructure Programs (P40 OD010440).

### C. elegans genotyping

The following oligonucleotides were used to genotypes *C. elegans* strains used in this study: *daf-2(e1370)*: FW wt-caacacctcatcattactcaaaccaatatatag, Fw mut-caacacctcatcattactcaaaccaatatataa, Rev-ggaagctaatattatgaagaactttaagactaacttta; *cmtr-1(syb3613)* FW-aaaaaggcggaaacccccgatc, Rev wt-ccttttcaactctcctacaccg, Rev mut-tgatgagggtgtgctatcagag; *drh-1(ok3495)*: FW-taatgcttgttgctcatccg, Rev-acacgcaacgcagttttatt; *eol-1(fe152)* FW-caaatcggctgaatgatgatccgga, Rev mut-tgcttctggctgttccagtgtact, Rev wt-gcttctggctgttccagtgtacc; *eri-6(mg379)*: FW wt-gatgtttgacagaatcgtag, Fw mut-gatgtttgacagaatcgtaa, Rev-tactttcccggcgtcacaat; *glp-1(bn18)*: FW-caggaccagatgcgattac, Rev wt-cgagttcacgtgctactagcatcaattc, Rev mut-cgagttcacgtgctactagcatcaattt; *gfp*: FW-aaaggagaagaacttttcactggagt, Rev-tttgtatagttcatccatgccatgt; *his-71(bon99[K23M])*: FW wt-cagctggccactaaggtttg, FW mut-caactcgctaccatggtttgtc, Rev-ggtttcttgacacctccggt; *his-72(uge40[K27M]):* FW wt-gcccgcaaatcggctccaac, FW mut-caccaaggcagcccgcatgtc, Rev-ttggtgatggagcttaagcacgttc; *his-71(bon54[K36M])*: FW wt-caactaccggaggtgtcaagta, FW mut-ctccaactactggtggagttct, Rev-attggcgaaacagctcaacg; *his-71(bon98[K79M])*: FW-ctggaggaaaagctcctcgc, Rev wt-tcggtcttgaaatcttgagctagaa, Rev mut-ttggaaacggaggtcagtcata; *his-71(bon202[his-71::HA]) FW* gcaagcttccattccaacgtcttg, Rev gacgtcgtaagggtatgatccagatgtag; *isp-1(qm150)*: FW wt-caggagaaaaaagactgcataccaattag, Fw mut-caggagaaaaaagactgcataccaattaa, Rev-gtcaaactatcgtcgtgattctacaaaga; *micu-1(bon20)*: FW - ggtggatgatccgggatac, Rev wt-gcgaatcttgttgtttttccgc, Rev mut-cagtggccatgggcacc; *nrde-2(gg91)*: FW-ccttttcgttctgctcccct, Rev wt-cagcagcccttgtttgcgca, Rev mut-cagcagcccttgtttgcgct; *nuo-6(qm200)*: FW wt-atgtagaagagagcgaaaacggtac, Fw mut-atgtagaagagagcgaaaacggtat, Rev-tgataacatttgcgttgatgaaca; *wah-1(bon89)* FW wt-caccgtgtactgcttttggaag, Rev wt-ggcgaagaacccgaacttc, FW mut-cccactctccgttgatggct, Rev mut-tgcttagcctcctcactggc.

### Chromatin immunoprecipitation followed by sequencing (ChIP-seq) and data analysis

Frozen *C. elegans* tissue was sent to Active Motif Services (Carlsbad, CA) for ChIP-Seq. Active Motif prepared chromatin, performed ChIP reactions, generated libraries, sequenced the libraries and performed data analysis. In brief, tissue was pulverized with mortar and pestle in liquid nitrogen and then fixed in PBS + 1% formaldehyde at room temperature for 15 min. Fixation was stopped by the addition of 0.125 M glycine (final). Chromatin was isolated by adding lysis buffer and sonicating using the PIXUL® Multi-Sample Sonicator (Active Motif, Catalog #53130) to shear DNA to an average fragment size of 200–1000 bp. To determine chromatin yield, an aliquot of the sheared chromatin was reverse crosslinked at 65°C, treated with RNase and proteinase K, and subjected to DNA purification using SPRI beads (Beckman Coulter). DNA concentrations were measured using a Qubit Fluorometer (ThermoFisher), and total chromatin yield was extrapolated based on the original chromatin volume. For ChIP reactions, aliquots of chromatin (2 µg) were precleared with protein G agarose beads (Pierce). Immunoprecipitations were performed using antibodies specific to the target proteins of interest (8 µL of anti-H3K36me3, Cell Signaling Technologies, cat number 4909S, lot # 7, or 7 µL of H3K27me3, CST: 9733S). After washing, immune complexes were eluted from the beads using SDS buffer, treated with RNase and proteinase K, and de-crosslinked by overnight incubation at 65°C. ChIP DNA was then purified using phenol-chloroform extraction and ethanol precipitation. ChIP DNA libraries were prepared using DNA Library Prep Kit for Illumina^®^, cat number 53220. Library quality and fragment size distribution were assessed prior to sequencing on a NextSeq 2000 Illumina platform using paired-end 50 bp (PE50) reads with ∼30 million reads per sample for downstream genome-wide chromatin profiling and identification of protein binding sites or chromatin-associated features.

Raw sequencing reads were assessed for quality using FastQC (v0.11.9), and adapter sequences and low-quality bases were removed using Trim Galore (v0.6.7). Trimmed reads were aligned to the reference genome WBcel235/ce11 using BWA (v0.7.17) and converted to BAM format with SAMtools (v1.17). Alignments were filtered to remove duplicate reads (Picard v3.0.0), non-primary and unmapped reads, and reads overlapping blacklisted genomic regions. ChIP enrichment quality was evaluated using normalized and relative strand cross-correlation metrics (NSC/RSC) with PhantomPeakQualTools (v1.2.2), and fraction of reads in peaks (FRiP) scores were calculated as an additional quality metric. Signal-enriched regions were identified using epic2 (v0.0.52) for broad domains, using matched input samples as background controls. Peaks were annotated to nearby genes and genomic features using HOMER (v4.11), which was also used for known and de novo motif enrichment analyses. Filtered BAM files were converted to CPM-normalized bigWig tracks using deepTools (v3.5.1) for visualization. Differential peak analysis was performed by generating consensus peak count matrices using featureCounts (v2.0.1), followed by normalization with the trimmed mean of M-values (TMM) method and statistical analysis in edgeR (v4.0.2). Peaks with fewer than 10 total reads across samples were excluded, and differential peaks were defined using thresholds of FDR < 0.05 and |log2 fold change| > 1, followed by motif enrichment analysis of condition-specific peak sets using HOMER (v4.11). The ChIP-seq data have been deposited in GEO under accession number GSE354979.

### Dot blot assay

Total RNAs was extracted from control and AIFM1 KO HEK293T cells (see growth conditions below), as well as from OP50(xu363) bacteria expressing control and *nuo-1* dsRNA. For RNA extraction from bacteria, a single colony was grown overnight at 37°C in LB medium supplemented with ampicillin (100 µg/mL) and tetracycline (10 µg/mL). The following day, the overnight culture was diluted 1:10 in fresh ampicillin-containing LB medium and incubated for 1 h at 37°C. RNAi expression was subsequently induced by incubation with isopropyl β-D-1-thiogalactopyranoside (IPTG, 1 mM final concentration) at room temperature. For *C. elegans* experiments, animals were grown from hatching on control or *nuo-1* RNAi (OP50(xu363)) until the young adult stage. Animals were then collected, washed three times with water, and stored at −80°C until further processing. Total RNA was extracted using the RNeasy Mini Kit (50) (Qiagen 74104) following the manufacturer’s instructions. RNA concentration was measured using a NanoDrop 2000c spectrophotometer (Thermo Scientific). Samples within each experimental comparison were then diluted to equal concentrations as follows: 400 ng/μL for cells, 17 ng/μL for bacteria, and 400 ng/μL and 700 ng/μL for *C.elegans* samples. RNA samples were loaded onto a Hybond-N+ nylon transfer membrane (Amersham Hybond^TM^ -N^+^, RPN203B from cytiva) using a BioDot apparatus for 1 h, until the membrane was completely dry. Then, total RNAs were crosslinked for 3 h at 75°C followed by a wash with 0.05% TBST for 5 min. The membrane was blocked with 5% milk for 1h and incubated with the anti-mouse J2 dsRNA primary antibody (Cell Signaling Technology 76651L, dilution 1:1000) overnight at 4°C. The next day, the membrane was washed three times with 0.05% TBST for 10 min each and incubated with the goat anti-mouse Poly-HRP secondary antibody (Invitrogen 32230, dilution 1:2000) for 2 h at room temperature. The membrane was washed again three times with 0.05% TBST for 10 min each, and a Bio-Rad ChemiDoc XRS+ system was used for imaging the signal. As a loading control, total RNA was stained with 0.3% w/v methylene blue in 30% v/v ethanol and 70% v/v H_2_O for 5min. Then the membrane was washed three times with water for 10 min and imaged using the Bio-Rad ChemiDoc XRS+ system.

### Histone Extraction and LC-MS/MS Analysis

For histone post-translational modification (PTM) analysis, *nuo-6(qm200)* and *nuo-6;his-71[K36M]* animals were harvested on day 1 of adulthood. Histones were extracted using hypotonic lysis followed by acid extraction with 0.4 N H₂SO₄ at 4°C. The extracted histones were precipitated using trichloroacetic acid (TCA), washed twice with cold acetone, air-dried, and resuspended in water containing phosphatase and deacylase inhibitors. The extracted proteins were subsequently separated by SDS-PAGE and visualized using Coomassie Brilliant Blue staining. The histone-containing gel bands were excised, cut into small pieces, and destained using 50% acetonitrile (ACN) in 50 mM ammonium bicarbonate (NH_4_HCO_3_). Gel pieces were subjected to propionylation using propionic anhydride to block unmodified lysine residues. This reaction was performed twice at pH 8-9. Subsequently, proteins were digested in-gel using Trypsin/Lys-C Mix (0.02 μg/μL) at 37°C for 16 h. Peptides were extracted using a solution containing 5% trifluoroacetic acid (TFA) and 50% ACN, followed by sonication and centrifugation. The combined peptide extracts were dried by vacuum centrifugation at 45°C and desalted using C18 Stage Tip columns. Peptide analysis was performed using liquid chromatography-tandem mass spectrometry (LC-MS/MS). Peptides were separated on a column packed with Acclaim PepMap RPLC C18 (100 μm × 170 mm, 3 μm particle size, 100 Å pore size) using 0.1% formic acid in water (mobile phase A) and 80% ACN containing 0.1% formic acid (mobile phase B), at a flow rate of 600 nL/min over a 136-min gradient. Mass spectrometry was performed with a 2.0-s cycle time and collision energy of 30. Raw mass spectrometry data were converted into MS1 and MS2 files using MSConvertGUI. Histone PTMs analysis was performed using EpiProfile2.1_Celegans in MATLAB. A peptide mass tolerance of 20ppm was applied for MS1-based peptide signal extraction and quantification. Histone PTMs, including lysing methylation (mono-, di-, and trymethylation), lysine acetylation, and other modifications supported by the EpiProfile2.1_Celegans workflow, were analysed. The raw histone post-translational modification (PTM) data have been deposited in the ProteomeXchange via the PRIDE under accession number PXD087430.

### Immunofluorescence

For immunofluorescence analysis, cells were fixed in 4% PFA, permeabilized, and blocked with PBS containing 5% normal goat serum and 0.5% Triton X-100. Cells were subsequently incubated with anti-dsRNA monoclonal antibody K1 (Jena Bioscience, RNT-SCI-10020200), J2 antibody (CST, 76651) and anti-TOM20 antibody (Proteintech, 11802-1-AP) overnight at 4°C. Following thorough washing, samples were incubated with the corresponding Alexa Fluor–conjugated secondary antibodies for 2 h at room temperature. Nuclear staining was performed using Hoechst-33342 for 30 min. Finally, cells were mounted on glass slides using fluorescence mounting medium (Dako) for subsequent imaging and analysis. Immunofluorescence-stained cells were imaged using an Airyscan Zeiss LSM900 confocal microscope with a 63x oil-immersion objective. Images were then processed in ZEN blue software (Carl Zeiss), analysed and visualised with Fiji/ImageJ.

### Lifespan assays

Eggs were extracted by bleaching isogenic *C. elegans* populations with alkaline hypochlorite solution on the first day of egg-laying adults. For standard lifespan assays, eggs were incubated at 20°C (for *glp-1* mutants, at 25°C) after bleaching. Adult animals were then transferred to fresh NGM plates seeded with *E. coli* OP50-1 (CGC, Minnesota) every other day, and scored as dead when they failed to respond to touch by a platinum wire. Animals that were lost, bagged, or had erupted vulva were counted as censored. For lifespan assays with *N. Parisii* infection, eggs were extracted as described above and incubated on OP50-1 at 20°C until they reached larva L4 stage. L4 larvae were selected and transferred to fresh NGM plates seeded with OP50-1 containing *N. Parisii* for two days at 20°C. Adult animals were scored as described above and transferred every other day to fresh OP50-1 plates until all animals were dead.

### N. Parisii preparation

*Nematocida Parisii* (ERTm1, ATCC PRA-289) was used in this study. Synchronized wild-type(N2) worms at L1/L2 and L4/young adult stages were prepared separately on the experiment day for *N. Parisii* culture initiation. Immediately after thawing at room temperature, *N. Parisii* stock was diluted in 5X concentrated OP50-1 and added to NGM plates. Animals were then incubated at 20°C for two days. Successful infection was indicated by developmental arrest in L1/L2 worms. L4/young adults continued to grow normally. Adult animals were collected and washed five times with M9 buffer, following by mechanical disruption on ice for 1 min using a pestle to release microsporidia. The lysate was centrifuged at 1000g for 5 sec and the supernatant was collected. The homogenization steps were repeated 4-5 times. Supernatants were pooled, filtered through a 40 µm cell strainer (Falcon), and diluted 1:1 in M9 buffer containing 30% glycerol. The final concentration of glycerol was 15%. The microsporidia extract was aliquoted and frozen at −80°C for 3 h in a controlled-rate freezing box before storage in liquid nitrogen. *C. elegans* SX2635 was used to determine the minimum *N. Parisii* concentration required for this study. *N. Parisii* stock was diluted at various ratios in 5X concentrated OP50-1 and added to L4-stage ERT54 *jyIs8[pals-5::GFP+myo-2p::mCherry]X* animals. After maintaining at 20°C for 1.5 days, the percentage of nematodes with increased GFP intensity relative to the uninfected control group was quantified. All *N. Parisii* used in this study were prepared from the same batch.

### Preparation of Orsay virus lysate

Synchronized L1 larvae of *C. elegans* strain JU1580 from a freshly starved plate were exposed to Orsay virus lysate, seeded on NGM-M plates and incubated at 20 °C until gravid adults. Infected worms were synchronized and L1 per plate were again mixed with Orsay virus lysate and seeded onto NGM-L plates and incubated at 20 °C until gravid adults. Animals were collected with M9 buffer and washed twice by centrifugation (1500g, 30 sec). The pellet was resuspended in 1 mL M9, transferred to 1.5 mL tubes and disrupted with sterile silicon carbide beads using a Precellys homogenizer. The homogenized worms were centrifuged (21000g, 2 min), and the supernatant was filtered through a 0.22 µm syringe filter into a fresh tube on ice. Filtrate was aliquoted, flash-frozen in liquid nitrogen, and stored at −80°C.

### SDS-PAGE and western blotting

Synchronized adult animals were collected and washed three times with H_2_O, then flash-frozen in liquid nitrogen and stored at −80°C. Pellets were lysed by sonication in ice-cold RIPA buffer (Sigma) containing protease and phosphatase inhibitors. Supernatants were collected after centrifugation at 2000g for 5 min at 4°C. The protein concentration was quantified using Bradford reagent (Sigma). Protein samples of equal amount were boiled in Laemmli buffer at 95°C for 5 min. Total protein (15 µg per well) was loaded onto 15% polyacrylamide gels and separated by SDS-PAGE. Nitrocellulose membranes (Bio-Rad) were used to transfer proteins in a Trans-Blot Turbo semi-dry transfer system (Bio-Rad). Membranes were blocked with 5% BSA (Roth) in 0.05% TBST for 1h at room temperature, and incubated with primary antibodies overnight at 4°C. Following a 30-min wash in 0.05% TBST, blots were incubated with secondary antibodies for 1 h at room temperature and washed again for 30 min before imaging on a LI-COR Odyssey Infrared Imaging System. Band intensities were measured using ImageJ. The antibodies used in this study were as follows: anti-α-Tubulin (sigma T6074), Anti-GFP (Roche 11814460001), rabbit anti-HA (Sigma, H6908), Goat polyclonal IRDye 680RD anti-Mouse IgG (LI-COR Biosciences, 926-68070).

### Statistics

Statistical analyses were performed using GraphPad Prism software. Comparisons between two groups were conducted using Student’s t-test, whereas comparisons among three or more groups were performed using one-way ANOVA followed by appropriate post hoc corrections as mentioned in the figure legends. The number of biological replicates for each experiment is indicated in the corresponding figure legends. For lifespan assays, a separate supplementary table is provided, reporting the median lifespan for each individual experiment. Statistical p-values were calculated using the log-rank (Mantel-Cox) test.

For RNA-seq analysis, counts profiles were generated using the lengthScaledTPM approach. Metadata were defined according to the experimental groups. Prior to differential expression analysis, low expression genes were filtered out by retaining genes with at least 10 counts in two or more samples. Differential expression analyses were performed using DESeq2 in R. Genes were considered significantly differentially expressed when the absolute shrunk log2 fold change > 1 and the adjusted p-value (padj) < 0.05. Gene Set Enrichment Analysis (GSEA) was performed using ranked genes according to the Wald statistic obtained from the DeSeq2 analysis. Volcano plots were generated using GraphPad Prism 10. Surrogate variable analysis (SVA) was performed to account for potential technical variation between separate sequencing runs. Comparisons within the same datasets were performed without SVA adjustment.

For ChIP-seq analysis, read counts were quantified across consensus peak regions, generating a count matrix with peaks as rows and samples as columns. Differential peak analysis was performed in R using edgeR package. Count data was normalized using the trimmed mean of M-values (TMM) method. Regions with fewer than 10 reads across all samples were excluded prior to differential analysis. Differential peaks were defined by |log2FC| > 1 and FDR < 0.05. For visualization, filtered BAM files were converted to bigWig format using deepTools, with normalization by counts per million (CPM) method. Metagene profiles and heatmaps were generated from the normalized bigWig files to visualize ChIP-seq signals across gene bodies and their 3kb upstream and downstream flanking regions. Genomic tracks were generated using pyGenomeTracks.

Histone PTM forms detected in at least two of three biological replicates in both *nuo-6(qm200)* and *nuo-6(qm200);his-71[K36M]* groups were retained for downstream analysis. The relative abundance of each histone PTM peptide form was calculated by dividing its MS1 peak area by the sum of the peak areas of all quantified modification forms sharing the same peptide sequence within each sample. The bar plot of the relative abundance of histone PTMs was generated using GraphPad Prism. Differences in relative abundance between the two groups were assessed using Welch’s t-test. Histone PTM forms with unadjusted p-values < 0.05 were considered candidates for differential abundance. Data are presented as mean ± standard error of the mean (SEM) (n=3 biological replicates per group).

### Viral infection and determination of GFP/TOF ratio

Synchronized L1 larvae (1000 worms per plate) were soaked in 30 µL Orsay virus stock for 15 min, then seeded onto NGM-M plates and incubated at 20°C until D1A. Worms were collected, washed with M9, and analyzed using a large-particle flow cytometer (COPAS Vision BioSorter, Union Biometrica) measuring time-of-flight (TOF), extinction, and fluorescence. TOF and extinction were used to gate adult nematodes. For quantification of GFP signals, COPAS Vision output files were imported into R and processed on a per-object basis. The analysis included only D1A worms classified as “infected” or “uninfected” based on the previously defined gates. For each animal, total green fluorescence integral was normalized to TOF to correct for size differences. Mean GFP/TOF values were then calculated to represent the average size-corrected fluorescence per nematode. Group comparisons were performed using one-way ANOVA. For the control and *nuo-1* RNAi experiments, an overnight culture of OP50xu363 RNAi bacteria was prepared by inoculating a single colony from a freshly streaked plate into 5 mL of LB broth supplemented with ampicillin (100 µg/mL) and tetracycline (10 µg/mL). Cultures were incubated at 37°C with shaking for 20 h. Then, the overnight culture was diluted 1:10 into fresh LB medium containing ampicillin (100 µg/mL) and incubated at 37°C with shaking for 45 min. Gene expression was induced by addition of isopropyl β-D-1-thiogalactopyranoside (IPTG) to a final concentration of 1 mM, followed by mixing. Induced bacterial cultures were seeded onto NGM plates. Synchronization of *C. elegans* was performed by bleaching gravid adults, and eggs were transferred onto NGM plates seeded with either control or *nuo-1* RNAi bacteria. The next day, L1 larvae were filtered and infected or mock-infected as described above, and transferred onto NGM plates seeded with either *nuo-1* RNAi bacteria or control RNAi bacteria. Infected worms were incubated at 20°C until day 1 of adulthood, then the animals were collected in M9 and analysis was performed using the COPAS Vision BioSorter (Union Biometrica) to determine the GFP/TOF ratio as previously described.

## Acknowledgements

We would like to thank Ms. Christiane Bartling-Kirsch for her remarkable support; Dr. Florian A. Steiner (University of Geneva, Switzerland) and Dr. Jonathan Pettitt (University of Aberdeen, UK) for their help with some of the reagents used in this manuscript; Dr. Benjamin Jussila and Dr. Jennifer A. Lawson (InVivo Biosystems, Eugene, Oregon 97402, USA) for their help with gene editing; the team at Active Motif (Ms. Bethsy Resendiz, Dr. Michelle Wragg, Dr. Matthias Spiller-Becker, and Dr. Katelyn Chabot) for their valuable support and assistance with the ChIP experiments; Prof. Matthias Schmid (University of Bonn), Prof. Dagmar Wachten (University of Bonn) and Prof. Diego De Stefani (University of Padova) for their constructive suggestions on our work; MtoZ Biolabs (www.mtoz-biolabs.com) for their support with the histone modification analysis; Dr. Philip Denner, Dr. Dominik Stappert and Ms Birgit Friedrichs for their technical support. This research was supported by the DZNE institutional budget. DB and DE are members of the ETERNITY project consortium (EU Horizon Europe MSCA-DN, grant number 101072759). BX was supported by a China Scholarship Council (CSC) fellowship (grant number 202108110050). IMM is supported by the Deutsche Forschungsgemeinschaft (DFG, German Research Foundation)-SPP2453, project number 541647076 (DB: grant recipient). FL and TH received funding from the Deutsche Forschungsgemeinschaft (DFG, CRC 1678, grant agreement no. 520471345). EC was supported by the UKRI Biotechnology and Biological Sciences Research Council (BBSRC) through the EastBio Doctoral Training Partnership (BB/T00875X/1). MDB is supported by the Helmholtz Association and the German Research Foundation (DFG) (SFB1454 project number 432325352, IGK2168/2 project number 272482170). DB and MDB are members of the excellence cluster ImmunoSensation2 (EXC2151 project number 390873048). Some of the schemes were created in BioRender.com. Bano, D. (2027) https://BioRender.com/r0lqxda

## Author contribution

**Beijia Xie:** Investigation, Formal analysis, Visualization.

**Mrityunjoy Mondal:** Investigation, Formal analysis, Visualization.

**Rossella Erminia Ciliberti:** Investigation, Formal analysis, Visualization.

**Ioanna-Maria Menegatou:** Investigation, Formal analysis, Visualization.

**Yiru Wang:** Investigation, Formal analysis.

**Felix Langerscheidt**: Investigation, Formal analysis.

**Antonia Piazzesi:** Investigation, Formal analysis.

**Elena De Domenico:** Investigation, Formal analysis.

**Stefan Paulusch:** Investigation, Formal analysis.

**Eileen Clemens:** Reagents.

**Madeleine Crask:** Investigation.

**Marc D. Beyer:** Reagents, Resources.

**Dan Ehninger:** Resources.

**Thorsten Hoppe:** Investigation.

**Daniele Bano:** Conceptualization, Formal analysis, Writing-Original Draft, Writing-review and editing, Visualization, Supervision, Project administration, Funding acquisition.

## Declaration of generative AI and AI-assisted technologies in the manuscript preparation process

Large-language models (ChatGPT, Google Gemini) were used to assist with language editing, grammatical corrections, and improving the clarity and readability of the manuscript. Following the use of these tools, the corresponding author reviewed and edited the content and takes full responsibility for the scientific accuracy, interpretations, and conclusions of the published article.

---

**Supplementary figure S1 (relative to figure 1).**
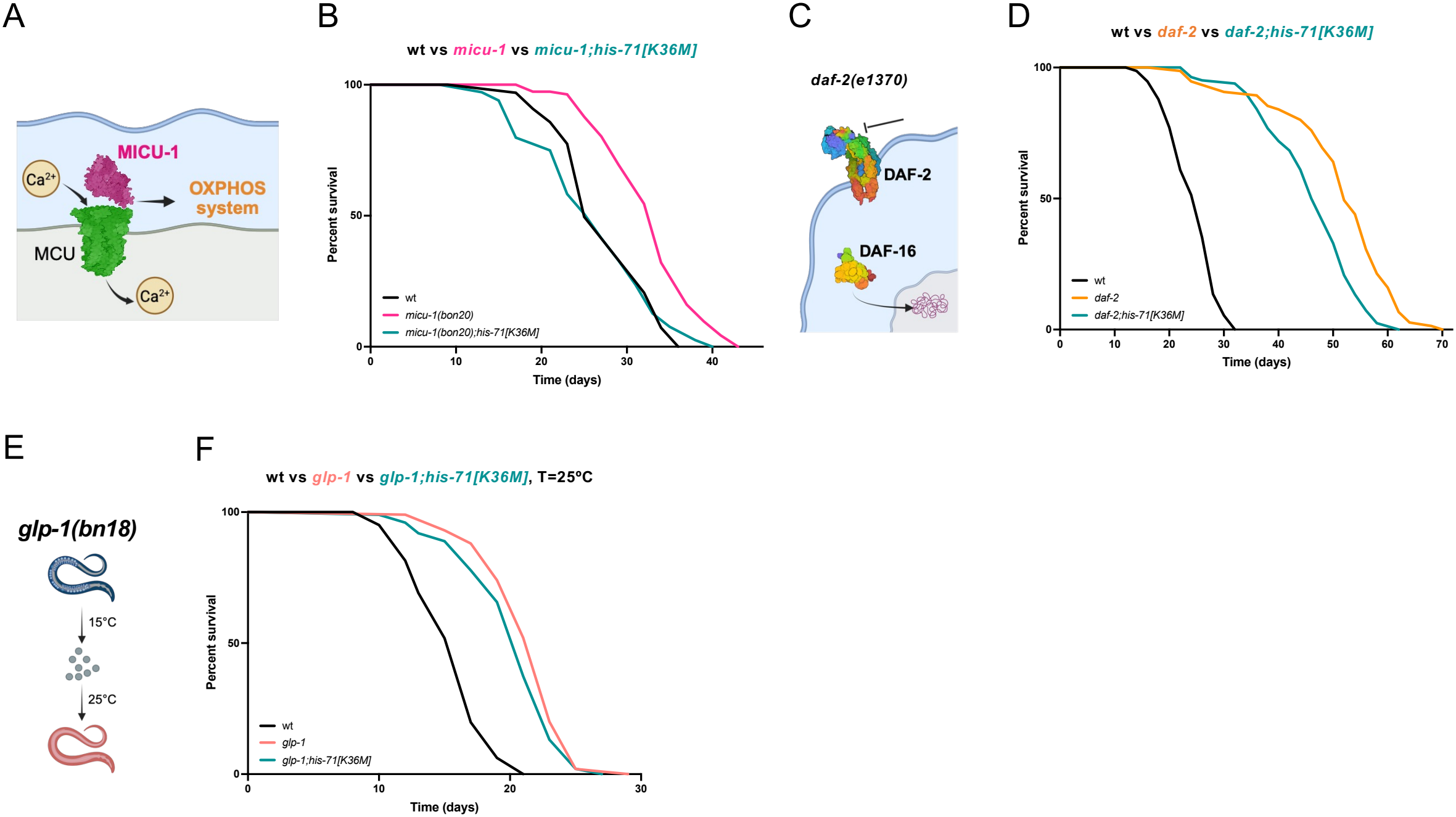
(A) Schematic representation of mitochondrial calcium uniporter (MCU) and MICU-1 regulating calcium uptake into the matrix and having an influence on the OXPHOS system. Created in BioRender. Bano, D. (2027). (B) Representative lifespans of wt (N2), *micu-1(bon20)*, and *micu-1(bon20);his-71(bon54[K36M])* at 20°C. (C) Schematic illustration of the insulin/IGF-1/DAF-2 signaling. Hypomorphic *daf-2(e1370)* mutation promotes the nuclear translocation of DAF-16. Created in BioRender. Bano, D. (2027). (D) Representative lifespans of wt (N2), *daf-2(e1370)* and *daf-2(e1370);his-71(bon54[K36M])* at 20°C. (E) Schematic representation of the experiment with the temperature-sensitive *glp-1(bn18)* mutants. Animals were maintained at 15°C, then bleached and extracted eggs were transferred at 25°C to assess their survival. (F) Lifespan assay of wt (N2), *glp-1(bn18)*, and *glp-1(bn18);his-71(bon54[K36M]* at 25°C.

**Supplementary figure S2 (relative to figure 2).**
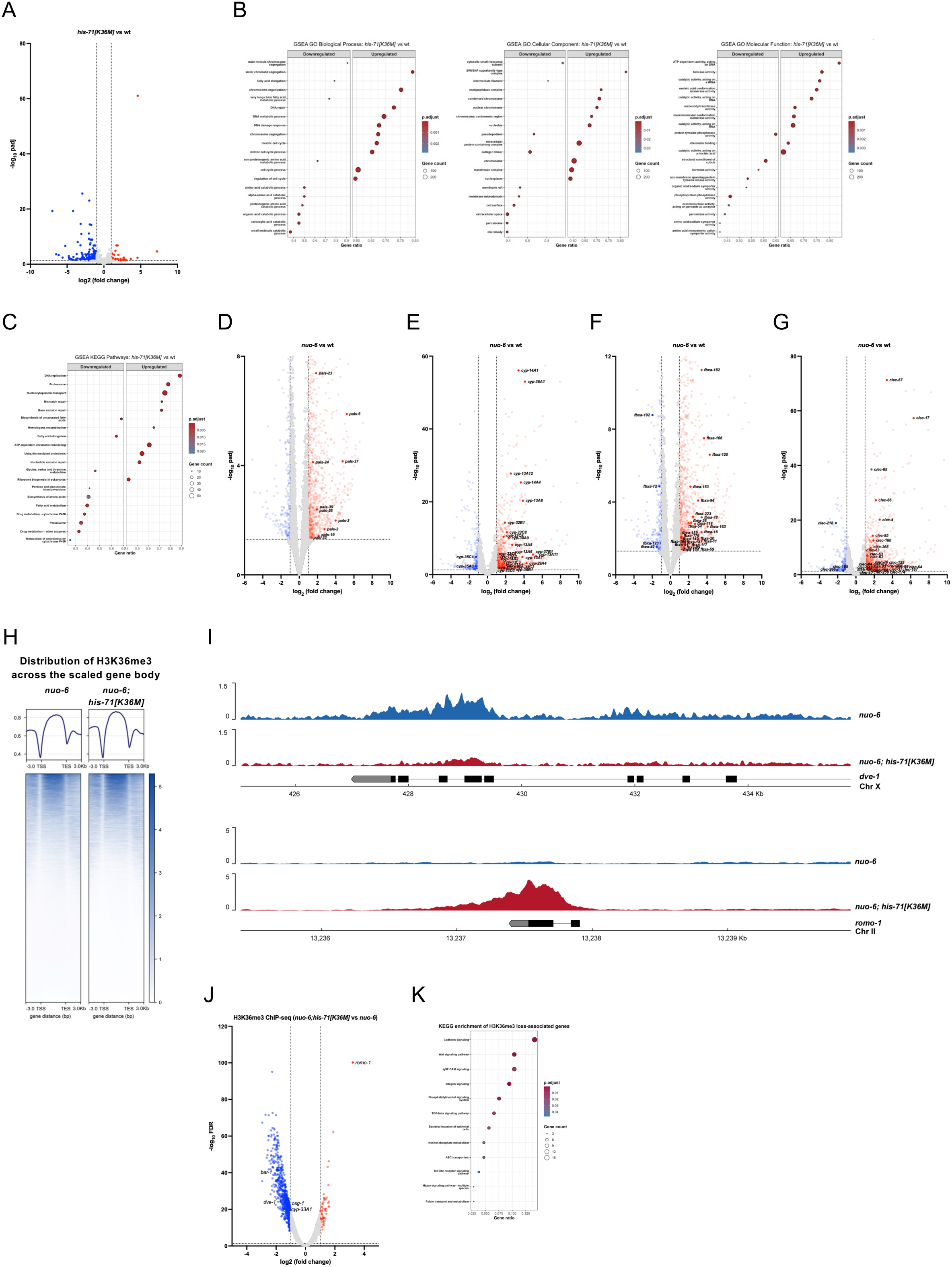
(A) Volcano plot of *his-71[K36M]* vs wt grown on control (C) RNAi. The significance thresholds were |log_2_ (fold change) | > 1 and adjusted p-value (*padj*) < 0.05. Significantly upregulated and downregulated genes were shown in red and blue, respectively. (B) GSEA GO enrichment analysis in *his-71[K36M*] vs wt. Top 20 enriched GO terms from each category (BP, CC, MF) are shown. (C) GSEA KEGG enrichment analysis in *his-71[K36M]* vs wt. Top 20 enriched pathways are shown. (D-G) Zoomed-in view of the volcano plots comparing the gene expression profiles between *nuo-6(qm200)* and wt. Antiviral response genes, drug detoxification genes, *clec* genes and *fbxa* genes are shown in D, E, F, and G. (H) Distribution of H3K36me3 across the scaled gene body in *nuo-6(qm200)* and *nuo-6(qm200);his-71[K36M]* animals. (I) Genome browser tracks representing H3K36me3 ChIP-seq signals in *nuo-6* and *nuo-6;his-71[K36M]*. The upper and lower panels represent the H3K36me3 profiles at the *dve-1* and *romo-1* loci, respectively. (J) Differential H3K36me3 peak analysis comparing *nuo-6;his-71[K36M]* vs *nuo-6*. Red indicates regions with significantly increased H3K36me3 enrichment, blue indicated regions with significantly decreased enrichment. (K) KEGG pathway analysis of genes associated with regions showing H3K36me3 loss in *nuo-6;his-71[K36M]* relative to *nuo-6*.

**Supplementary figure S3 (relative to figure 3).**
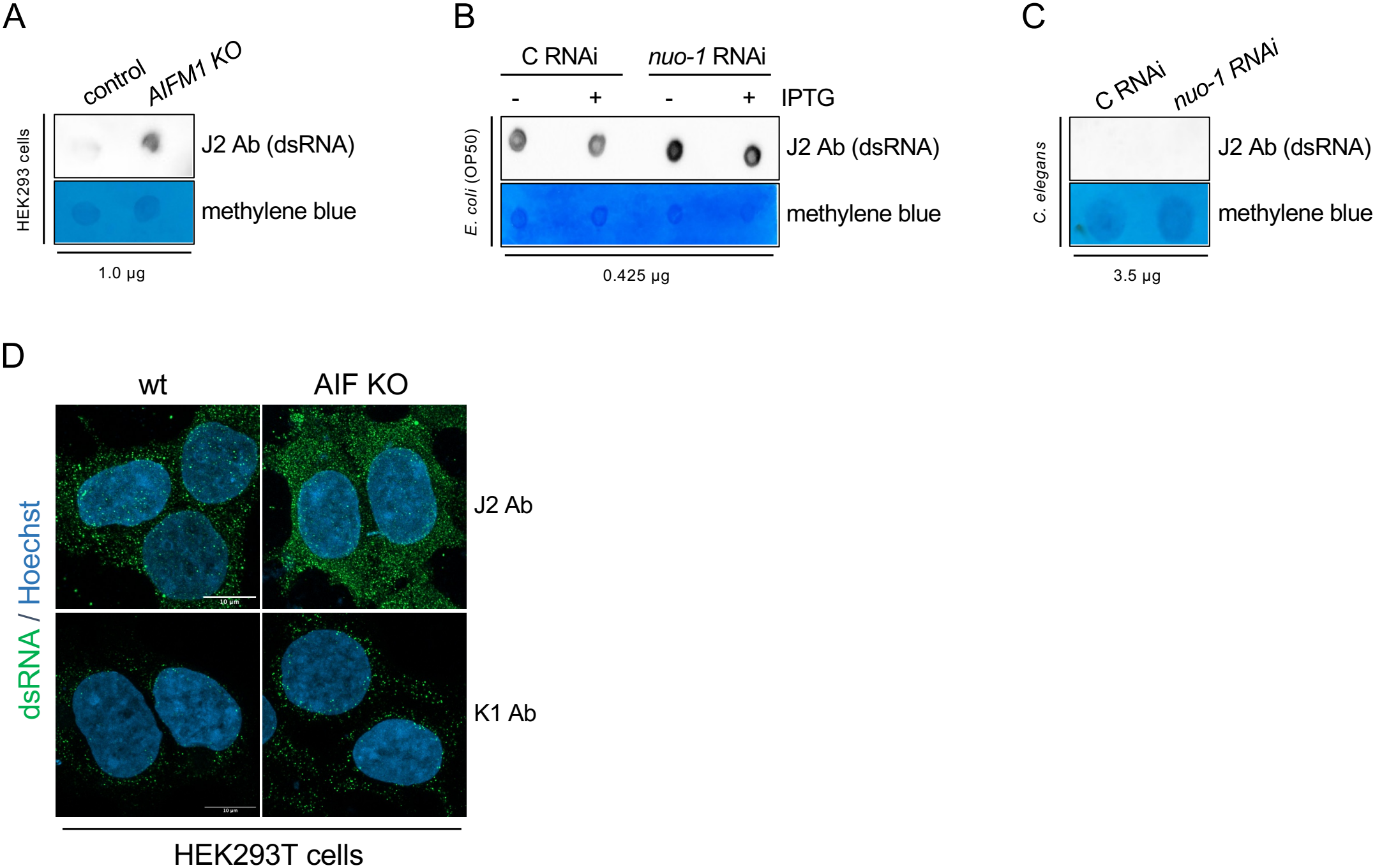
(A-C) Dot blot assay for the detection of dsRNA. (A) AIF KO HEK293T cells show upregulation of dsRNA in comparison to controls. (B) *E. coli* (OP50-1) expressing dsRNA against *nuo-1* exhibits a higher dsRNA signal compared to controls. (C) In *C. elegans* fed with dsRNA against *nuo-1*, dsRNA signal was not detected. (D) Confocal image analysis of control and AIFM1 KO HEK293T cells stained either with J2 or K1 antibody against dsRNAs (green), and Hoechst to visualize nuclei (blue).

**Supplementary figure S4 (relative to figure 4).**
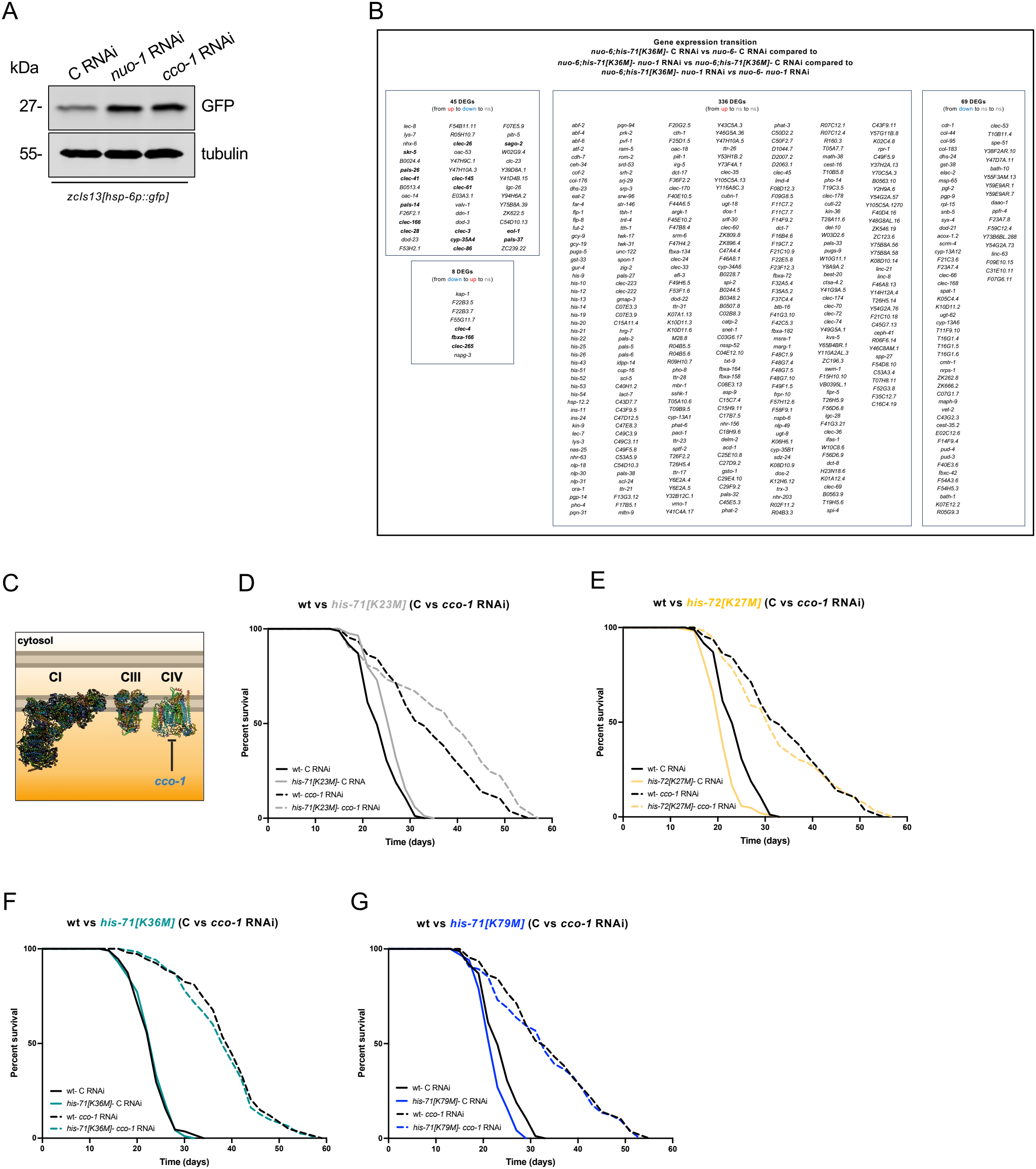
(A) Western blot analysis of animals expressing *zcIs13[hsp-6p::gfp]* grown on control, *nuo-1* and *cco-1* RNAi bacteria. Exposure to dsRNA against *nuo-1* and *cco-1* promotes the expression of *zcIs13[hsp-6p::gfp]*, a well-known maker of the unfolded protein response (UPR^mt^) and a proxy of OXPHOS inhibition. (B) Table summarizing gene expression transition (relative to Figure 4G). (C) Schematic representation of the mitochondrial respiratory complexes showing *cco-1* manipulation affecting CIV. (D-G) Representative lifespan assay of wt (N2) and H3.3 PTM mutant animals grown on *cco-1* RNAi (OP50 bacteria). Genotypes and RNAi conditions are indicated for each individual panel. For some panels, wt-C RNAi and wt-*cco-1* RNAi served as common references across conditions (see Supplementary table ST1).

**Supplementary figure S5 (relative to figure 5).**
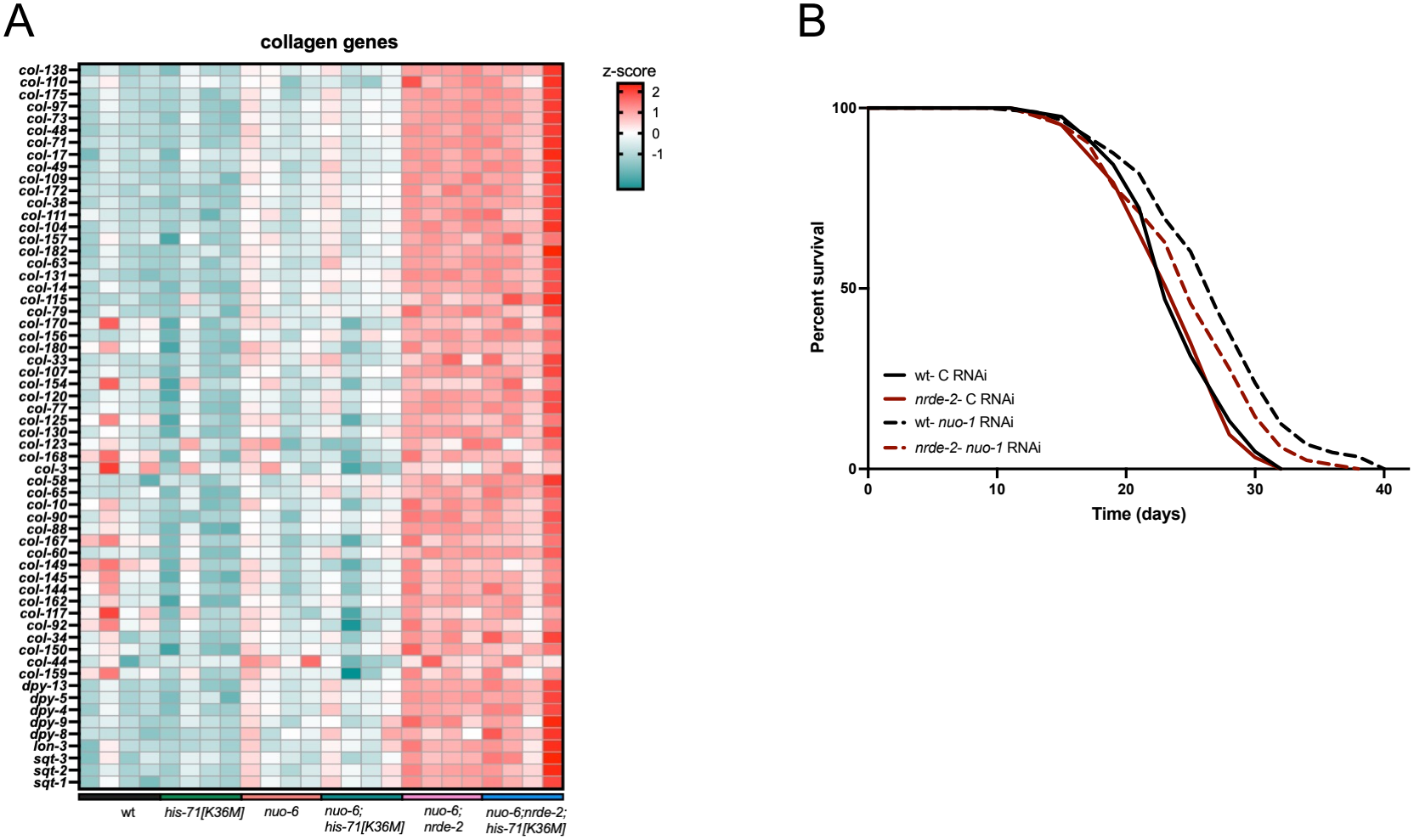
(A) Heatmap reports the expression of dysregulated collagen genes in the indicated strains. Expression values were log-transformed and normalized by row to Z-scores. Color-code is from red (higher expression) to dark green (lower expression). (B) Representative lifespan assay of wt (N2) and *nrde-2(gg91)* on control and *nuo-1* RNAi bacteria.

**Supplementary table ST1.** Lifespan assays performed at 20℃. ST1 includes genotypes, total number of animals (dead and censored events), median and maximum lifespan (days) for each individual experiments (Exp). Log-rank (Mantel-Cox) test was used to calculate statistical *p* values, relative to one of more genotypes, as indicated below.

| **Lifespan assay (20°C)- Figure 1C-F** |  |  |  |  |  |
| **Exp** | **Genotypes** | **Dead (Censored)** | **Median** | **Max** | ***p* value** |
|---|---|---|---|---|---|
| 1.1 | wt (N2) | 116(13) | 26 | 36 | - |
|  | *his-71(bon99[K23M])* | 191(24) | 29 | 38 | <0.0001<sup>a</sup> |
| 1.2 | wt (N2) | 100(15) | 25 | 39 | - |
|  | *his-71(bon99[K23M])* | 133(14) | 25 | 39 | 0.6468<sup>a</sup> |
| 1.3 | wt (N2) | 96(4) | 26 | 35 | - |
|  | *his-72(uge40[K27M])* | 129(2) | 24 | 34 | 0.0024<sup>a</sup> |
| 1.4 | wt (N2) | 92(17) | 26 | 34 | - |
|  | *his-72(uge40[K27M])* | 88(18) | 24 | 34 | 0.0011<sup>a</sup> |
|  | *his-71(bon54[K36M])* | 71(10) | 24 | 34 | 0.4670<sup>a</sup> |
| 1.5 | wt (N2) | 84(6) | 26 | 34 | - |
|  | *his-72(uge40[K27M])* | 63(18) | 24 | 32 | 0.0028<sup>a</sup> |
| 1.6 | wt (N2) | 120(15) | 25 | 34 | - |
|  | *his-71(bon54[K36M])* | 90(20) | 26 | 30 | 0.0002<sup>a</sup> |
| 1.7 | wt (N2) | 94(12) | 24 | 32 | - |
|  | *his-71(bon54[K36M])* | 64(25) | 23 | 28 | 0.1124<sup>a</sup> |
| 1.8 | wt (N2) | 64(17) | 25 | 36 | - |
|  | *his-71(bon98[K79M])* | 62(11) | 26 | 35 | 0.1167<sup>a</sup> |
| 1.9 | wt (N2) | 114(15) | 25 | 35 | - |
|  | *his-71(bon98[K79M])* | 128(15) | 25 | 33 | 0.0697<sup>a</sup> |
| 1.10 | wt (N2) | 94(19) | 24 | 32 | - |
|  | *his-71(bon98[K79M])* | 131(10) | 24 | 30 | 0.1850<sup>a</sup> |
| <sup>a</sup> *p* values for comparisons with wt (N2) |  |  |  |  |  |
| **Lifespan assay (20°C)- Figure 1H-K** |  |  |  |  |  |
| **Exp** | **Genotypes** | **Dead (Censored)** | **Median** | **Max** | ***p* value** |
| 2.1 | wt (N2) | 81(10) | 27 | 35 | - |
|  | *nuo-6(qm200)* | 113(83) | 33 | 52 | <0.0001<sup>a</sup> |
|  | *nuo-6(qm200);his-71(bon99[K23M])* | 98(85) | 35 | 54 | <0.0001<sup>a</sup><br>0.6962<sup>b</sup> |
|  | *nuo-6(qm200);his-71(bon54[K36M])* | 76(471) | 25 | 45 | 0.0705<sup>a</sup><br><0.0001<sup>b</sup> |
| 2.2 | wt (N2) | 66(15) | 25 | 37 | - |
|  | *nuo-6(qm200)* | 98(92) | 31 | 45 | <0.0001<sup>a</sup> |
|  | *nuo-6(qm200);his-71(bon99[K23M])* | 117(95) | 35 | 49 | <0.0001<sup>a</sup><br>0.0004<sup>b</sup> |
|  | *nuo-6(qm200);his-71(bon54[K36M])* | 99(437) | 23 | 53 | 0.2733<sup>a</sup><br>0.0087<sup>b</sup> |
| 2.3 | wt (N2) | 76(8) | 26 | 36 | - |
|  | *nuo-6(qm200)* | 121(89) | 34 | 48 | <0.0001<sup>a</sup> |
|  | *nuo-6(qm200);his-72(uge40[K27M])* | 114(114) | 26 | 36 | 0.3306<sup>a</sup><br><0.0001<sup>b</sup> |
| 2.4 | wt (N2) | 67(10) | 24 | 36 | - |
|  | *nuo-6(qm200)* | 85(27) | 38 | 52 | <0.0001<sup>a</sup> |
|  | *nuo-6(qm200);his-72(uge40[K27M])* | 114(32) | 26 | 46 | 0.0010<sup>a</sup><br><0.0001<sup>b</sup> |
| 2.5 | wt (N2) | 74(17) | 23 | 33 | - |
|  | *nuo-6(qm200)* | 74(70) | 31 | 44 | <0.0001<sup>a</sup> |
|  | *nuo-6(qm200);his-72(uge40[K27M])* | 38(42) | 27 | 42 | <0.0001<sup>a</sup><br>0.0415<sup>b</sup> |
| 2.6 | wt (N2) | 72(9) | 23 | 35 | - |
|  | *nuo-6(qm200)* | 77(85) | 31 | 47 | <0.0001<sup>a</sup> |
|  | *nuo-6(qm200);his-71(bon54[K36M])* | 19(108) | 23 | 39 | 0.5933<sup>a</sup><br>0.0003<sup>b</sup> |
| 2.7 | wt (N2) | 73(21) | 23 | 33 | - |
|  | *nuo-6(qm200)* | 273(201) | 35 | 51 | <0.0001<sup>a</sup> |
|  | *nuo-6(qm200);his-71(bon98[K79M])* | 270(395) | 33 | 51 | <0.0001<sup>a</sup><br>0.1016<sup>b</sup> |
| 2.8 | wt (N2) | 76(13) | 25 | 35 | - |
|  | *nuo-6(qm200)* | 110(71) | 33 | 53 | <0.0001<sup>a</sup> |
|  | *nuo-6(qm200);his-71(bon98[K79M])* | 94(143) | 35 | 47 | <0.0001<sup>a</sup><br>0.0460<sup>b</sup> |
| <sup>a</sup> *p* values for comparisons with wt (N2).<br><sup>b</sup> *p* values for comparisons with *nuo-6(qm200)*. |  |  |  |  |  |
| **Lifespan assay (20°C)- Figure 1M** |  |  |  |  |  |
| **Exp** | **Genotypes** | **Dead (Censored)** | **Median** | **Max** | ***p* value** |
| 3.1 | wt (N2) | 83(21) | 23 | 33 | - |
|  | *his-71(bon54[K36M])* | 94(13) | 23 | 33 | 0.5842<sup>a</sup> |
|  | *wah-1(bon89)* | 91(59) | 27 | 37 | <0.0001<sup>a</sup> |
|  | *wah-1(bon89);his-71(bon54[K36M])* | 83(67) | 23 | 31 | 0.9018<sup>a</sup><br><0.0001<sup>b</sup> |
| 3.2 | wt (N2) | 92(11) | 23 | 33 | - |
|  | *his-71(bon54[K36M])* | 75(28) | 23 | 33 | 0.8201<sup>a</sup> |
|  | *wah-1(bon89)* | 90(56) | 26 | 38 | <0.0001<sup>a</sup> |
|  | *wah-1(bon89);his-71(bon54[K36M])* | 99(51) | 23 | 35 | 0.9947<sup>a</sup><br><0.0001<sup>b</sup> |
| 3.3 | wt (N2) | 76(27) | 23 | 33 | - |
|  | *his-71(bon54[K36M])* | 77(24) | 23 | 33 | 0.3348<sup>a</sup> |
|  | *wah-1(bon89)* | 97(53) | 26 | 38 | <0.0001<sup>a</sup> |
|  | *wah-1(bon89);his-71(bon54[K36M])* | 88(62) | 22 | 32 | 0.3359<sup>a</sup><br><0.0001<sup>b</sup> |
| <sup>a</sup> *p* values for comparisons with wt (N2).<br><sup>b</sup> *p* values for comparisons with *wah-1(bon89)*. |  |  |  |  |  |
| **Lifespan assay (20°C)- Figure 1N** |  |  |  |  |  |
| **Exp** | **Genotypes** | **Dead (Censored)** | **Median** | **Max** | ***p* value** |
| 4.1 | wt (N2) | 82(22) | 22 | 32 | - |
|  | *isp-1(qm150)* | 136(145) | 36 | 53 | <0.0001<sup>a</sup> |
|  | *isp-1(qm150);his-71(bon54[K36M])* | 136(140) | 34 | 52 | <0.0001<sup>a</sup><br>0.1453<sup>b</sup> |
| 4.2 | wt (N2) | 61(6) | 23 | 31 | - |
|  | *isp-1(qm150)* | 44(49) | 33 | 47 | <0.0001<sup>a</sup> |
|  | *isp-1(qm150);his-71(bon54[K36M])* | 62(44) | 33 | 41 | <0.0001<sup>a</sup><br>0.2297<sup>b</sup> |
| 4.3 | wt (N2) | 78(20) | 24 | 32 | - |
|  | *isp-1(qm150)* | 61(78) | 30 | 50 | <0.0001<sup>a</sup> |
|  | *isp-1(qm150);his-71(bon54[K36M])* | 93(50) | 30 | 50 | <0.0001<sup>a</sup><br>0.8590<sup>b</sup> |
| <sup>a</sup> *p* values for comparisons with wt (N2).<br><sup>b</sup> *p* values for comparisons with *isp-1(qm150)*. |  |  |  |  |  |
| **Lifespan assay (20°C)- *Nematocida parisii* infection (from adulthood)- Figure 2N** |  |  |  |  |  |
| **Exp** | **Genotypes** | **Dead (Censored)** | **Median** | **Max** | ***p* value** |
| 5.1 | wt (N2) | 25(90) | 7 | 8 | - |
|  | *his-71(bon54[K36M])* | 23(69) | 7 | 8 | 0.5736<sup>a</sup> |
|  | *nuo-6(qm200)* | 68(54) | 8 | 11 | 0.0115<sup>a</sup> |
|  | *nuo-6(qm200);his-71(bon54[K36M])* | 47(73) | 7 | 10 | <0.0001<sup>a</sup><br>0.9274<sup>b</sup> |
| 5.2 | wt (N2) | 45(125) | 6 | 9 | - |
|  | *his-71(bon54[K36M])* | 68(111) | 7 | 9 | 0.8696<sup>a</sup> |
|  | *nuo-6(qm200)* | 40(80) | 7 | 10 | 0.0373<sup>a</sup> |
|  | *nuo-6(qm200);his-71(bon54[K36M])* | 61(60) | 7 | 10 | <0.0001<sup>a</sup><br>0.0816<sup>b</sup> |
| <sup>a</sup> *p* values for comparisons with wt (N2).<br><sup>b</sup> *p* values for comparisons with *nuo-6(qm200)*. |  |  |  |  |  |
| **Lifespan assay (20°C)- Control (C: empty vector) RNAi bacteria- Figure 3B**<br>**Lifespan assay (20°C)- Control (C: empty vector) and *nuo-1* RNAi bacteria- Figure 5J**<br>**Lifespan assay (20°C)- *nuo-1* RNAi bacteria- Figure 4D** |  |  |  |  |  |
| **Exp** | **Genotypes and RNAi conditions** | **Dead (Censored)** | **Median** | **Max** | ***p* value** |
| 6.1 | wt (N2)- C RNAi | 78(10) | 26 | 34 | - |
|  | *his-71(bon54[K36M])*- C RNAi | 65(5) | 24 | 32 | 0.0807<sup>a</sup> |
|  | *nuo-6(qm200)*- C RNAi | 166(110) | 30 | 48 | <0.0001<sup>a</sup> |
|  | *nuo-6(qm200);his-71(bon54[K36M])*- C RNAi | 160(321) | 23 | 41 | 0.5069<sup>a</sup><br><0.0001<sup>c</sup> |
|  | *drh-1(ok3495)*- C RNAi | 73(2) | 25 | 29 | <0.0001<sup>a</sup> |
|  | *drh-1(ok3495);his-71(bon54[K36M])*- C RNAi | 70(20) | 23 | 33 | 0.0560<sup>a</sup><br>0.8584<sup>b</sup> |
|  | *nuo-6(qm200);drh-1(ok3495)*- C RNAi | 102(113) | 28 | 40 | <0.0001<sup>a</sup><br><0.0001<sup>c</sup> |
|  | *nuo-6(qm200);drh-1(ok3495);his-71(bon54[K36M])*- C RNAi | 132(387) | 24 | 44 | 0.8668<sup>a</sup><br><0.0001<sup>c</sup><br>0.1730<sup>d</sup> |
|  | wt (N2)- *nuo-1* RNAi | 143(15) | 30 | 40 | <0.0001<sup>a</sup> |
|  | *his-71(bon54[K36M])- nuo-1* RNAi | 84(11) | 24 | 32 | 0.0667<sup>a</sup><br>0.8708<sup>b</sup><br><0.0001<sup>e</sup> |
|  | *nuo-6(qm200)- nuo-1* RNAi | 129(12) | 32 | 54 | <0.0001<sup>a</sup><br>0.6258<sup>c</sup> |
|  | *nuo-6(qm200);his-71(bon54[K36M])- nuo-1* RNAi | 122(98) | 31 | 47 | 0.5069<sup>a</sup><br><0.0001<sup>b</sup><br><0.0001<sup>d</sup><br>0.2548<sup>f</sup> |
|  | *drh-1(ok3495)- nuo-1* RNAi | 93(9) | 23 | 35 | 0.0739<sup>a</sup><br><0.0001<sup>e</sup> |
|  | *drh-1(ok3495);his-71(bon54[K36M])- nuo-1* RNAi | 75(19) | 21 | 31 | <0.0001<sup>a</sup><br>0.0015<sup>b</sup><br><0.0001<sup>e</sup><br><0.0001<sup>g</sup> |
|  | *nuo-6(qm200);drh-1(ok3495)- nuo-1* RNAi | 133(49) | 32 | 54 | <0.0001<sup>a</sup><br>0.2993<sup>c</sup><br>0.6987<sup>f</sup> |
|  | *nuo-6(qm200);drh-1(ok3495);his-71(bon54[K36M])- nuo-1* RNAi | 131(143) | 30 | 48 | <0.0001<sup>a</sup><br>0.0111<sup>c</sup><br>0.1128<sup>e</sup><br>0.0033<sup>f</sup><br>0.0646<sup>g</sup> |
| 6.2 | wt (N2)- C RNAi | 93(10) | 25 | 33 | - |
|  | *his-71(bon54[K36M])*- C RNAi | 67(35) | 25 | 35 | 0.7251<sup>a</sup> |
|  | *nuo-6(qm200)*- C RNAi | 101(118) | 29 | 47 | <0.0001<sup>a</sup> |
|  | *nuo-6(qm200);his-71(bon54[K36M])*- C RNAi | 153(252) | 25 | 37 | 0.8799<sup>a</sup><br><0.0001<sup>c</sup> |
|  | *drh-1(ok3495)*- C RNAi | 90(9) | 23 | 31 | 0.0001<sup>a</sup> |
|  | *drh-1(ok3495);his-71(bon54[K36M])]*- C RNAi | 62(33) | 21 | 33 | <0.0001<sup>a</sup><br>0.0007<sup>b</sup> |
|  | *nuo-6(qm200);drh-1(ok3495)*- C RNAi | 101(171) | 25 | 41 | 0.0753<sup>a</sup><br>0.0001<sup>c</sup> |
|  | *nuo-6(qm200);drh-1(ok3495);his-71(bon54[K36M])*- C RNAi | 122(233) | 23 | 39 | 0.9171<sup>a</sup><br><0.0001<sup>c</sup><br>0.7711<sup>d</sup> |
|  | wt (N2)- *nuo-1* RNAi | 87(15) | 27 | 35 | 0.0110<sup>a</sup> |
|  | *his-71(bon54[K36M])- nuo-1* RNAi | 70(22) | 25 | 35 | 0.4764<sup>b</sup><br>0.0047<sup>e</sup> |
|  | *nuo-6(qm200)- nuo-1* RNAi | 111(33) | 33 | 47 | <0.0001<sup>a</sup><br>0.0007<sup>c</sup> |
|  | *nuo-6(qm200);his-71(bon54[K36M])- nuo-1* RNAi | 154(104) | 31 | 47 | <0.0001<sup>a</sup><br><0.0001<sup>b</sup><br><0.0001<sup>d</sup><br>0.1652<sup>f</sup> |
|  | *drh-1(ok3495)- nuo-1* RNAi | 107(7) | 23 | 35 | 0.0029<sup>a</sup><br><0.0001<sup>e</sup> |
|  | *drh-1(ok3495);his-71(bon54[K36M])- nuo-1* RNAi | 80(20) | 25 | 35 | 0.4710<sup>a</sup><br>0.3698<sup>b</sup><br>0.0043<sup>e</sup><br><0.0001<sup>g</sup> |
|  | *nuo-6(qm200);drh-1(ok3495)- nuo-1* RNAi | 89(48) | 33 | 47 | <0.0001<sup>a</sup><br>0.0065<sup>c</sup><br>0.5765<sup>f</sup> |
|  | *nuo-6(qm200);drh-1(ok3495);his-71(bon54[K36M])- nuo-1* RNAi | 115(52) | 31 | 43 | <0.0001<sup>a</sup><br>0.5946<sup>c</sup><br><0.0001<sup>e</sup><br>0.0007<sup>f</sup><br>0.1023<sup>g</sup> |
| <sup>a</sup> *p* values for comparisons with wt (N2)- C RNAi.<br><sup>b</sup> *p* values for comparisons with *his-71(bon54[K36M])*- C RNAi.<br><sup>c</sup> *p* values for comparisons with *nuo-6(qm200)*- C RNAi.<br><sup>d</sup> *p* values for comparisons with *nuo-6(qm200);his-71(bon54[K36M])*- C RNAi.<br><sup>e</sup> *p* values for comparisons with wt (N2)- *nuo-1* RNAi.<br><sup>f</sup> *p* values for comparisons with *nuo-6(qm200)- nuo-1* RNAi.<br><sup>g</sup> *p* values for comparisons with *nuo-6(qm200);his-71(bon54[K36M])- nuo-1* RNAi.<br>Experimental design: the same wt (N2), *his-71(bon54[K36M])*, *nuo-6(qm200)*, and *nuo-6(qm200);his-71(bon54[K36M])* plates served as a common reference across: Exp 6.1 and Exp 6.1b; Exp 6.2 and Exp 6.2b. |  |  |  |  |  |
| **Lifespan assay (20°C)- Control (C: empty vector) RNAi bacteria- Figure 3C** |  |  |  |  |  |
| **Exp** | **Genotypes and RNAi conditions** | **Dead (Censored)** | **Median** | **Max** | ***p* value** |
| 6.1b | wt (N2) | 78(10) | 26 | 34 | - |
|  | *his-71(bon54[K36M])* | 65(5) | 24 | 32 | 0.0807<sup>a</sup> |
|  | *nuo-6(qm200)* | 166(110) | 30 | 48 | <0.0001<sup>a</sup> |
|  | *nuo-6(qm200);his-71(bon54[K36M])* | 160(321) | 23 | 41 | 0.5069<sup>a</sup><br><0.0001<sup>c</sup> |
|  | *eri-6(mg379)* | 105(3) | 30 | 38 | <0.0001<sup>a</sup> |
|  | *eri-6(mg379); his-71(bon54[K36M])* | 68(28) | 23 | 33 | <0.0001<sup>a</sup><br>0.0447<sup>b</sup> |
|  | *eri-6(mg379);nuo-6(qm200)* | 39(166) | 26 | 46 | 0.0018<sup>a</sup><br>0.0197<sup>c</sup> |
|  | *eri-6(mg379);nuo-6(qm200);his-71(bon54[K36M])* | 51(239) | 26 | 38 | 0.9036<sup>a</sup><br><0.0001<sup>c</sup><br>0.9559<sup>d</sup> |
| 6.2b | wt (N2) | 93(10) | 25 | 33 | - |
|  | *his-71[K36M]* | 67(35) | 25 | 35 | 0.7251<sup>a</sup> |
|  | *nuo-6(qm200)* | 101(118) | 29 | 47 | <0.0001<sup>a</sup> |
|  | *nuo-6(qm200);his-71(bon54[K36M])* | 153(252) | 25 | 37 | 0.8799<sup>a</sup><br><0.0001<sup>c</sup> |
|  | *eri-6(mg379)* | 98(17) | 27 | 33 | 0.1711<sup>a</sup> |
|  | *eri-6(mg379);his-71(bon54[K36M])* | 63(25) | 25 | 33 | 0.0592<sup>a</sup><br>0.0915<sup>b</sup> |
|  | *eri-6(mg379);nuo-6(qm200)* | 36(172) | 27 | 39 | 0.0391<sup>a</sup><br>0.0133<sup>c</sup> |
|  | *eri-6(mg379);nuo-6(qm200);his-71(bon54[K36M])* | 71(246) | 23 | 43 | 0.7512<sup>a</sup><br><0.0001<sup>c</sup><br>0.7921<sup>d</sup> |
| <sup>a</sup> *p* values for comparisons with wt (N2).<br><sup>b</sup> *p* values for comparisons with *his-71(bon54[K36M]).*<br><sup>c</sup> *p* values for comparisons with *nuo-6(qm200).*<br><sup>d</sup> *p* values for comparisons with *nuo-6(qm200);his-71(bon54[K36M]).*<br>Experimental design: the same wt (N2), *his-71(bon54[K36M])*, *nuo-6(qm200)*, and *nuo-6(qm200);his-71(bon54[K36M])* plates served as a common reference across: Exp 6.1 and Exp 6.1b; Exp 6.2 and Exp 6.2b. |  |  |  |  |  |
| **Lifespan assay (20°C)- Control (C: empty vector) RNAi bacteria- Figure 3F**<br>**Lifespan assay (20°C)- Control (C: empty vector) and *nuo-1* RNAi bacteria- Figure 5K** |  |  |  |  |  |
| **Exp** | **Genotypes** | **Dead (Censored)** | **Median** | **Max** | ***p* value** |
| 7.1 | wt (N2)- C RNAi | 109(14) | 24 | 34 | - |
|  | wt (N2)- *nuo-1* RNAi | 101(49) | 28 | 39 | <0.0001<sup>a</sup> |
|  | *nuo-6(qm200)*- C RNAi | 91(109) | 30 | 40 | <0.0001<sup>a</sup> |
|  | *nuo-6(qm200)- nuo-1* RNAi | 196(29) | 30 | 42 | <0.0001<sup>a</sup><br>0.0049<sup>b</sup> |
|  | *nuo-6(qm200);his-71(bon54[K36M])*- C RNAi | 102(98) | 24 | 35 | 0.9597<sup>a</sup><br><0.0001<sup>c</sup> |
|  | *nuo-6(qm200);his-71(bon54[K36M])- nuo-1* RNAi | 113(87) | 29 | 40 | <0.0001<sup>a</sup><br>0.0022<sup>b</sup> |
|  | *nuo-6(qm200);eol-1(fe152);his-71(bon54[K36M])*- C RNAi | 89(91) | 24 | 37 | 0.1487<sup>a</sup><br><0.0001<sup>b</sup> |
|  | *nuo-6(qm200);eol-1(fe152);his-71(bon54[K36M])- nuo-1* RNAi | 86(94) | 29 | 41 | <0.0001<sup>a</sup><br>0.2660<sup>b</sup> |
| 7.2 | wt (N2)- C RNAi | 108(17) | 24 | 36 | - |
|  | wt (N2)- *nuo-1* RNAi | 123(27) | 29 | 40 | <0.0001<sup>a</sup> |
|  | *nuo-6(qm200)*- C RNAi | 95(105) | 30 | 41 | <0.0001<sup>a</sup> |
|  | *nuo-6(qm200)- nuo-1* RNAi | 155(45) | 29 | 41 | <0.0001<sup>a</sup><br>0.4292<sup>b</sup> |
|  | *nuo-6(qm200);his-71(bon54[K36M])*- C RNAi | 93(107) | 23 | 36 | 0.4501<sup>a</sup><br><0.0001<sup>b</sup> |
|  | *nuo-6(qm200);his-71(bon54[K36M])- nuo-1* RNAi | 100(100) | 29 | 40 | <0.0001<sup>a</sup><br>0.0784<sup>b</sup> |
|  | *nuo-6(qm200);eol-1(fe152);his-71(bon54[K36M])*- C RNAi | 154(51) | 25 | 37 | 0.1298<sup>a</sup><br><0.0001<sup>b</sup> |
|  | *nuo-6(qm200);eol-1(fe152);his-71(bon54[K36M])- nuo-1* RNAi | 156(44) | 30 | 41 | <0.0001<sup>a</sup><br>0.3693<sup>b</sup> |
| 7.3 | wt (N2)- C RNAi | 111(14) | 24 | 34 | - |
|  | wt (N2)- *nuo-1* RNAi | 107(43) | 29 | 40 | <0.0001<sup>a</sup> |
|  | *nuo-6(qm200)*- C RNAi | 103(97) | 29 | 41 | <0.0001<sup>a</sup> |
|  | *nuo-6(qm200)- nuo-1* RNAi | 115(85) | 29 | 40 | <0.0001<sup>a</sup><br>0.0049<sup>b</sup> |
|  | *nuo-6(qm200);his-71(bon54[K36M])*- C RNAi | 101(99) | 23 | 36 | 0.7170<sup>a</sup><br><0.0001<sup>b</sup> |
|  | *nuo-6(qm200);his-71(bon54[K36M])- nuo-1* RNAi | 115(85) | 29 | 41 | <0.0001<sup>a</sup><br>0.0022<sup>b</sup> |
|  | *nuo-6(qm200);eol-1(fe152);his-71(bon54[K36M])*- C RNAi | 147(53) | 25 | 37 | 0.0004<sup>a</sup><br><0.0001<sup>b</sup> |
|  | *nuo-6(qm200);eol-1(fe152);his-71(bon54[K36M])- nuo-1* RNAi | 151(49) | 29 | 41 | <0.0001<sup>a</sup><br>0.0712<sup>b</sup> |
| <sup>a</sup> *p* values for comparisons with wt (N2)- C RNAi.<br><sup>b</sup> *p* values for comparisons with *nuo-6(qm200)*- C RNAi. |  |  |  |  |  |
| **Lifespan assay (20°C)- Control (C: empty vector) and *nuo-1* RNAi bacteria- Figure 4C** |  |  |  |  |  |
| **Exp** | **Genotypes** | **Dead (Censored)** | **Median** | **Max** | ***p* value** |
| 8.1 | wt (N2)- C RNAi | 84(16) | 24 | 34 | - |
|  | wt (N2)- *nuo-1* RNAi | 81(22) | 27 | 38 | <0.0001<sup>a</sup> |
|  | *his-71(bon54[K36M])*- C RNAi | 76(28) | 22 | 34 | 0.1014<sup>a</sup> |
|  | *his-71(bon54[K36M])- nuo-1* RNAi | 77(22) | 24 | 34 | 0.6447<sup>a</sup><br>0.2838<sup>b</sup> |
| <sup>a</sup> *p* values for comparisons with wt (N2)- C RNAi.<br><sup>b</sup> *p* values for comparisons with *his-71(bon54[K36M])*- C RNAi. |  |  |  |  |  |
| **Lifespan assay (20°C)- Control (C: empty vector) and *GFP* RNAi bacteria- Figure 4M** |  |  |  |  |  |
| **Exp** | **Genotypes** | **Dead (Censored)** | **Median** | **Max** | ***p* value** |
| 9.1 | wt (N2)- C RNAi | 88(21) | 25 | 31 | - |
|  | wt (N2)- *GFP* RNAi | 79(21) | 25 | 31 | 0.0042<sup>a</sup> |
|  | *his-71(bon54[K36M])*- C RNAi | 86(23) | 24 | 34 | 0.3302<sup>a</sup> |
|  | *his-71(bon54[K36M])- GFP* RNAi | 75(34) | 26 | 35 | 0.1193<sup>a</sup> |
|  | *nuo-6(qm200)*- C RNAi | 60(92) | 31 | 42 | <0.0001<sup>a</sup> |
|  | *nuo-6(qm200)- GFP* RNAi | 74(82) | 31 | 42 | <0.0001<sup>a</sup><br>0.6292<sup>b</sup> |
|  | *nuo-6(qm200);his-71(bon54[K36M])*- C RNAi | 84(79) | 24 | 37 | 0.0005<sup>a</sup><br><0.0001<sup>b</sup> |
|  | *nuo-6(qm200);his-71(bon54[K36M])- GFP* RNAi | 83(87) | 27 | 37 | 0.0001<sup>a</sup><br><0.0001<sup>b</sup> |
| 9.2 | wt (N2)- C RNAi | 79(12) | 25 | 34 | - |
|  | wt (N2)- *GFP* RNAi | 75(18) | 25 | 30 | 0.8383<sup>a</sup> |
|  | *his-71(bon54[K36M])*- C RNAi | 100(19) | 25 | 40 | 0.9539<sup>a</sup> |
|  | *his-71(bon54[K36M])- GFP* RNAi | 68(43) | 25 | 30 | 0.2952<sup>a</sup> |
|  | *nuo-6(qm200)*- C RNAi | 71(95) | 31 | 41 | <0.0001<sup>a</sup> |
|  | *nuo-6(qm200)- GFP* RNAi | 78(89) | 31 | 42 | <0.0001<sup>a</sup><br>0.8189<sup>b</sup> |
|  | *nuo-6(qm200);his-71(bon54[K36M])*- C RNAi | 75(86) | 24 | 37 | 0.0034<sup>a</sup><br><0.0001<sup>b</sup> |
|  | *nuo-6(qm200);his-71(bon54[K36M])- GFP* RNAi | 85(90) | 26 | 37 | <0.0001<sup>a</sup><br><0.0001<sup>b</sup> |
| 9.3 | wt (N2)- C RNAi | 96(13) | 25 | 35 | - |
|  | wt (N2)- *GFP* RNAi | 77(20) | 25 | 33 | 0.1675<sup>a</sup> |
|  | *his-71(bon54[K36M])*- C RNAi | 105(20) | 24 | 34 | 0.0178<sup>a</sup> |
|  | *his-71(bon54[K36M])- GFP* RNAi | 76(43) | 25 | 34 | 0.0750<sup>a</sup> |
|  | *nuo-6(qm200)*- C RNAi | 74(95) | 31 | 41 | <0.0001<sup>a</sup> |
|  | *nuo-6(qm200)- GFP* RNAi | 91(89) | 31 | 42 | <0.0001<sup>a</sup><br>0.7119<sup>b</sup> |
|  | *nuo-6(qm200);his-71(bon54[K36M])*- C RNAi | 77(89) | 24 | 37 | 0.0441<sup>a</sup><br><0.0001<sup>b</sup> |
|  | *nuo-6(qm200);his-71(bon54[K36M])- GFP* RNAi | 89(89) | 26 | 35 | 0.0059<sup>a</sup><br><0.0001<sup>b</sup> |
| <sup>a</sup> *p* values for comparisons with wt (N2)- C RNAi.<br><sup>b</sup> *p* values for comparisons with *nuo-6(qm200)*- C RNAi. |  |  |  |  |  |
| **Lifespan assay (20°C)- Control (C: empty vector) and *GFP* RNAi bacteria- Figure 4N-O** |  |  |  |  |  |
| **Exp** | **Genotypes** | **Dead (Censored)** | **Median** | **Max** | ***p* value** |
| 10.1 | wt (N2)- C RNAi | 90(20) | 24 | 31 | - |
|  | wt (N2)- *GFP* RNAi | 84(21) | 24 | 33 | 0.1221<sup>a</sup> |
|  | *zcIs13*- C RNAi | 82(11) | 23 | 34 | 0.1435<sup>a</sup> |
|  | *zcIs13- GFP* RNAi | 87(12) | 23 | 32 | 0.5150<sup>a</sup> |
|  | *his-71(bon54[K36M]);zcIs13*- C RNAi | 73(28) | 24 | 35 | 0.0066<sup>a</sup> |
|  | *his-71(bon54[K36M]);zcIs13- GFP* RNAi | 89(15) | 26 | 33 | 0.0038<sup>a</sup> |
|  | *nuo-6(qm200);zcIs13*- C RNAi | 60(92) | 31 | 42 | <0.0001<sup>a</sup> |
|  | *nuo-6(qm200);zcIs13- GFP* RNAi | 76(80) | 31 | 40 | <0.0001<sup>a</sup><br>0.0241<sup>b</sup> |
|  | *nuo-6(qm200);zcIs13;his-71(bon54[K36M])*- C RNAi | 110(42) | 24 | 35 | 0.0110<sup>a</sup><br><0.0001<sup>b</sup> |
|  | *nuo-6(qm200);his-71(bon54[K36M]);zcIs13- GFP* RNAi | 109(49) | 31 | 48 | <0.0001<sup>a</sup><br>0.0970<sup>b</sup> |
| 10.2 | wt (N2)- C RNAi | 92(17) | 24 | 31 | - |
|  | wt (N2)- *GFP* RNAi | 83(23) | 24 | 33 | 0.0397<sup>a</sup> |
|  | *zcIs13*- C RNAi | 88(17) | 24 | 35 | 0.0992<sup>a</sup> |
|  | *zcIs13- GFP* RNAi | 97(12) | 24 | 31 | 0.1909<sup>a</sup> |
|  | *his-71(bon54[K36M]);zcIs13*- C RNAi | 75(31) | 24 | 33 | 0.0192<sup>a</sup> |
|  | *his-71(bon54[K36M]);zcIs13- GFP* RNAi | 93(14) | 26 | 31 | 0.2022<sup>a</sup> |
|  | *nuo-6(qm200);zcIs13*- C RNAi | 68(95) | 31 | 43 | <0.0001<sup>a</sup> |
|  | *nuo-6(qm200);zcIs13- GFP* RNAi | 84(98) | 31 | 42 | <0.0001<sup>a</sup><br>0.0760<sup>b</sup> |
|  | *nuo-6(qm200);zcIs13;his-71(bon54[K36M])*- C RNAi | 85(72) | 24 | 35 | 0.0006<sup>a</sup><br><0.0001<sup>b</sup> |
|  | *nuo-6(qm200);his-71(bon54[K36M]);zcIs13- GFP* RNAi | 118(49) | 31 | 46 | <0.0001<sup>a</sup><br>0.6388<sup>b</sup> |
| 10.3 | wt (N2)- C RNAi | 83(17) | 24 | 33 | - |
|  | wt (N2)- *GFP* RNAi | 79(23) | 24 | 33 | 0.3788<sup>a</sup> |
|  | *zcIs13*- C RNAi | 90(25) | 24 | 35 | 0.6213<sup>a</sup> |
|  | *zcIs13- GFP* RNAi | 79(24) | 24 | 33 | 0.1524<sup>a</sup> |
|  | *his-71(bon54[K36M]);zcIs13*- C RNAi | 73(29) | 23 | 32 | 0.3905<sup>a</sup> |
|  | *his-71(bon54[K36M]);zcIs13- GFP* RNAi | 55(42) | 23 | 32 | 0.3890<sup>a</sup> |
|  | *nuo-6(qm200);zcIs13*- C RNAi | 139(130) | 30 | 41 | <0.0001<sup>a</sup> |
|  | *nuo-6(qm200);zcIs13- GFP* RNAi | 128(118) | 30 | 41 | <0.0001<sup>a</sup><br>0.2725<sup>b</sup> |
|  | *nuo-6(qm200);zcIs13;his-71(bon54[K36M])*- C RNAi | 139(127) | 23 | 35 | 0.9953<sup>a</sup><br><0.0001<sup>b</sup> |
|  | *nuo-6(qm200);his-71(bon54[K36M]);zcIs13- GFP* RNAi | 120(123) | 41 | 41 | <0.0001<sup>a</sup><br>0.9252<sup>b</sup> |
| <sup>a</sup> *p* values for comparisons with wt (N2)- C RNAi.<br><sup>b</sup> *p* values for comparisons with *nuo-6(qm200);zcIs13*- C RNAi. |  |  |  |  |  |
| **Lifespan assay (20°C)- Control (C: empty vector) RNAi bacteria- Figure 5B**<br>**Lifespan assay (20°C)- Control (C: empty vector) and *nuo-1* RNAi bacteria- Figure 5F and Supplementary figure S5B** |  |  |  |  |  |
| **Exp** | **Genotypes and RNAi conditions** | **Dead (Censored)** | **Median** | **Max** | ***p* value** |
| 11.1 | wt (N2)- C RNAi | 87(9) | 24 | 33 | - |
|  | *nuo-6(qm200)*- C RNAi | 126(108) | 30 | 43 | <0.0001<sup>a</sup> |
|  | *nuo-6(qm200); his-71(bon54[K36M])*- C RNAi | 88(383) | 24 | 39 | 0.0129<sup>a</sup><br><0.0001<sup>b</sup> |
|  | *nuo-6(qm200);nrde-2(gg91)*- C RNAi | 89(377) | 24 | 39 | 0.0918<sup>a</sup><br><0.0001<sup>b</sup> |
|  | *nuo-6(qm200);nrde-2(gg91);his-71(bon54[K36M])*- C RNAi | 34(522) | 22 | 35 | 0.6495<sup>a</sup><br>0.0132<sup>c</sup> |
|  | wt (N2)- *nuo-1* RNAi | 104(6) | 30 | 41 | <0.0001<sup>a</sup> |
|  | *nuo-6(qm200)- nuo-1* RNAi | 194(26) | 33 | 51 | <0.0001<sup>a</sup><br>0.0045<sup>b</sup> |
|  | *nuo-6(qm200);his-71(bon54[K36M])- nuo-1* RNAi | 136(252) | 30 | 51 | <0.0001<sup>a</sup><br><0.0001<sup>c</sup><br>0.0013<sup>e</sup> |
|  | *nuo-6(qm200);nrde-2(gg91)- nuo-1* RNAi | 182(292) | 30 | 43 | <0.0001<sup>a</sup><br>0.0023<sup>b</sup><br><0.0001<sup>e</sup> |
|  | *nuo-6(qm200);nrde-2(gg91);his-71(bon54[K36M])- nuo-1* RNAi | 119(355) | 26 | 45 | <0.0001<sup>a</sup><br>0.9449<sup>d</sup><br>0.0354<sup>f</sup> |
| 11.2 | wt (N2)- C RNAi | 68(7) | 24 | 36 | - |
|  | *nuo-6(qm200)*- C RNAi | 87(97) | 28 | 42 | <0.0001<sup>a</sup> |
|  | *nuo-6(qm200);his-71(bon54[K36M])*- C RNAi | 76(349) | 22 | 34 | 0.0617<sup>a</sup><br><0.0001<sup>b</sup> |
|  | *nuo-6(qm200);nrde-2(gg91)*- C RNAi | 46(268) | 24 | 38 | 0.5653<sup>a</sup><br>0.0001<sup>b</sup> |
|  | *nuo-6(qm200);nrde-2(gg91);his-71(bon54[K36M])*- C RNAi | 29(364) | 24 | 46 | 0.1639<sup>a</sup><br>0.0377<sup>c</sup> |
|  | wt (N2)- *nuo-1* RNAi | 76(7) | 28 | 40 | <0.0001<sup>a</sup> |
|  | *nuo-6(qm200)- nuo-1* RNAi | 134(21) | 32 | 50 | <0.0001<sup>a</sup><br><0.0001<sup>b</sup> |
|  | *nuo-6(qm200);his-71(bon54[K36M])- nuo-1* RNAi | 148(201) | 30 | 54 | <0.0001<sup>a</sup><br><0.0001<sup>c</sup><br>0.0944<sup>e</sup> |
|  | *nuo-6(qm200);nrde-2(gg91)- nuo-1* RNAi | 189(149) | 28 | 52 | <0.0001<sup>a</sup><br>0.0289<sup>d</sup><br>0.0051<sup>e</sup> |
|  | *nuo-6(qm200);nrde-2(gg91);his-71(bon54[K36M])- nuo-1* RNAi | 118(160) | 26 | 56 | <0.0001<sup>a</sup><br>0.1938<sup>d</sup><br>0.6756<sup>f</sup> |
| 11.3 | wt (N2)- C RNAi | 86(9) | 24 | 34 | - |
|  | *nuo-6(qm200)*- C RNAi | 109(101) | 28 | 42 | <0.0001<sup>a</sup> |
|  | *nuo-6(qm200);his-71(bon54[K36M])*- C RNAi | 44(377) | 24 | 38 | 0.1768<sup>a</sup><br>0.0149<sup>b</sup> |
|  | *nuo-6(qm200);nrde-2(gg91)*- C RNAi | 145(412) | 24 | 44 | 0.0204<sup>a</sup><br>0.0441<sup>b</sup> |
|  | *nuo-6(qm200);nrde-2(gg91);his-71(bon54[K36M])*- C RNAi | 61(332) | 22 | 36 | 0.0113<sup>a</sup><br>0.0035<sup>c</sup> |
|  | wt (N2)- *nuo-1* RNAi | 127(9) | 28 | 42 | <0.0001<sup>a</sup> |
|  | *nuo-6(qm200)- nuo-1* RNAi | 146(27) | 32 | 50 | <0.0001<sup>a</sup><br><0.0001<sup>b</sup> |
|  | *nuo-6(qm200);his-71(bon54[K36M])- nuo-1* RNAi | 130(170) | 28 | 50 | <0.0001<sup>a</sup><br>0.0018<sup>c</sup><br>0.0124<sup>e</sup> |
|  | *nuo-6(qm200);nrde-2(gg91)- nuo-1* RNAi | 257(183) | 28 | 44 | <0.0001<sup>a</sup><br>0.5692<sup>d</sup><br><0.0001<sup>e</sup> |
|  | *nuo-6(qm200);nrde-2(gg91);his-71(bon54[K36M])- nuo-1* RNAi | 194(130) | 26 | 48 | <0.0001<sup>a</sup><br>0.4770<sup>d</sup><br>0.0505<sup>f</sup> |
| <sup>a</sup> *p* values for comparisons with wt (N2)- C RNAi.<br><sup>b</sup> *p* values for comparisons with *nuo-6(qm200)*- C RNAi.<br><sup>c</sup> *p* values for comparisons with *nuo-6(qm200);his-71(bon54[K36M])*- C RNAi.<br><sup>d</sup> *p* values for comparisons with wt (N2)- *nuo-1* RNAi.<br><sup>e</sup> *p* values for comparisons with *nuo-6(qm200)- nuo-1* RNAi.<br><sup>f</sup> *p* values for comparisons with *nuo-6(qm200);his-71(bon54[K36M])- nuo-1* RNAi. |  |  |  |  |  |
| **Lifespan assay (20°C)- Supplementary figure S1B** |  |  |  |  |  |
| **Exp** | **Genotypes** | **Dead (Censored)** | **Median** | **Max** | ***p* value** |
| 12.1 | wt (N2) | 97(5) | 25 | 36 | - |
|  | *micu-1(bon20)* | 94(54) | 34 | 43 | <0.0001<sup>a</sup> |
|  | *micu-1(bon20);his-71(bon54[K36M])* | 127(54) | 27 | 40 | 0.6500<sup>a</sup><br><0.0001b |
| 12.2 | wt (N2) | 66(12) | 26 | 34 | - |
|  | *micu-1(bon20)* | 102(29) | 31 | 45 | <0.0001<sup>a</sup> |
|  | *micu-1(bon20);his-71(bon54[K36M])* | 116(91) | 25 | 43 | 0.0634<sup>a</sup><br><0.0001<sup>b</sup> |
| <sup>a</sup> *p* values for comparisons with wt (N2).<br><sup>b</sup> *p* values for comparisons with *micu-1(bon20)*. |  |  |  |  |  |
| **Lifespan assay (20°C)- Supplementary figure S1D** |  |  |  |  |  |
| **Exp** | **Genotypes** | **Dead (Censored)** | **Median** | **Max** | ***p* value** |
| 13.1 | wt (N2) | 74(16) | 26 | 32 | - |
|  | *daf-2(e1370)* | 75(32) | 52 | 70 | <0.0001<sup>a</sup> |
|  | *daf-2(e1370);his-71(bon54[K36M])* | 82(22) | 47 | 62 | <0.0001<sup>a</sup><br><0.0001<sup>b</sup> |
| 13.2 | wt (N2) | 75(5) | 24 | 32 | - |
|  | *daf-2(e1370)* | 86(18) | 54 | 68 | <0.0001<sup>a</sup> |
|  | *daf-2(e1370);his-71(bon54[K36M])* | 88(16) | 46 | 64 | <0.0001<sup>a</sup><br><0.0001<sup>b</sup> |
| 13.3 | wt (N2) | 80(13) | 23 | 31 | - |
|  | *daf-2(e1370)* | 86(21) | 53 | 65 | <0.0001<sup>a</sup> |
|  | *daf-2(e1370);his-71(bon54[K36M])* | 91(15) | 47 | 65 | <0.0001<sup>a</sup><br><0.0001<sup>b</sup> |
| <sup>a</sup> *p* values for comparisons with wt (N2).<br><sup>b</sup> *p* values for comparisons with *daf-2(e1370)*. |  |  |  |  |  |
| **Lifespan assay (25°C) – Supplementary figure S1F** |  |  |  |  |  |
| **Exp** | **Genotypes** | **Dead (Censored)** | **Median** | **Max** | ***p* value** |
| 14.1 | wt (N2) | 106(10) | 17 | 25 | - |
|  | *his-71(bon54[K36M])* | 86(8) | 16 | 23 | 0.0003<sup>a</sup> |
| 14.2 | wt (N2) | 99(7) | 16 | 24 | - |
|  | *his-71(bon54[K36M])* | 75(14) | 16 | 24 | 0.0688<sup>a</sup> |
| 14.3 | wt (N2) | 73(15) | 16 | 22 | - |
|  | *his-71(bon54[K36M])* | 67(28) | 14 | 20 | 0.0080<sup>a</sup> |
| 14.4 | wt (N2) | 81(13) | 21 | 17 | - |
|  | *glp-1(bn18)* | 100(0) | 29 | 23 | <0.0001<sup>a</sup> |
|  | *glp-1(bn18);his-71(bon54[K36M])* | 99(0) | 27 | 21 | <0.0001<sup>a</sup><br>0.0412<sup>b</sup> |
| 14.5 | wt (N2) | 87(9) | 16 | 20 | - |
|  | *glp-1(bn18)* | 100(0) | 22 | 26 | <0.0001<sup>a</sup> |
|  | *glp-1(bn18);his-71(bon54[K36M])* | 83(1) | 20 | 28 | <0.0001<sup>a</sup><br>0.0016<sup>b</sup> |
| 14.6 | wt (N2) | 75(7) | 17 | 21 | - |
|  | *glp-1(bn18)* | 99(1) | 23 | 29 | <0.0001<sup>a</sup> |
|  | *glp-1(bn18);his-71(bon54[K36M])* | 95(1) | 21 | 29 | <0.0001<sup>a</sup><br><0.0001<sup>b</sup> |
| <sup>a</sup> *p* values for comparisons with wt (N2).<br><sup>b</sup> *p* values for comparisons with *glp-1(bn18)*. |  |  |  |  |  |
| **Lifespan assay (20°C)- Control (C: empty vector) and *cco-1* RNAi- Supplementary figure S4D-G** |  |  |  |  |  |
| **Exp** | **Genotypes and RNAi conditions** | **Dead (Censored)** | **Median** | **Max** | ***p* value** |
| 15.1 | wt (N2)- C RNAi | 85(29) | 23 | 33 | - |
|  | *his-71(bon99[K23M])*- C RNAi | 85(17) | 27 | 35 | 0.0032<sup>a</sup> |
|  | *his-72(uge40[K27M])*- C RNAi | 104(44) | 21 | 33 | <0.0001<sup>a</sup> |
|  | *his-71(bon54[K36M])*- C RNAi | 94(26) | 25 | 37 | 0.1114<sup>a</sup> |
|  | *his-71(bon98[K79M])*- C RNAi | 119(13) | 23 | 29 | 0.0003<sup>a</sup> |
|  | wt (N2)- *cco-1* RNAi | 107(63) | 33 | 55 | <0.0001<sup>a</sup> |
|  | *his-71(bon99[K23M])- cco-1* RNAi | 94(49) | 39 | 57 | <0.0001<sup>a</sup><br>0.0042<sup>b</sup> |
|  | *his-72(uge40[K27M])- cco-1* RNAi | 56(36) | 31 | 57 | <0.0001<sup>a</sup><br>0.9108<sup>b</sup> |
|  | *his-71(bon54[K36M])- cco-1* RNAi | 96(74) | 37 | 59 | <0.0001<sup>a</sup><br>0.0050<sup>b</sup> |
|  | *his-71(bon98[K79M])- cco-1* RNAi | 74(91) | 33 | 53 | <0.0001<sup>a</sup><br>0.6323<sup>b</sup> |
| 15.2 | wt (N2)- C RNAi | 111(16) | 24 | 34 | - |
|  | *his-71(bon54[K36M])*- C RNAi | 96(15) | 24 | 32 | 0.8827<sup>a</sup> |
|  | wt (N2)- *cco-1* RNAi | 142(27) | 40 | 59 | <0.0001<sup>a</sup> |
|  | *his-71(bon54[K36M])- cco-1* RNAi | 112(69) | 38 | 58 | <0.0001<sup>a</sup><br>0.4488<sup>b</sup> |
| 15.3 | wt (N2)- C RNAi | 86(9) | 24 | 34 | - |
|  | *his-71(bon54[K36M])*- C RNAi | 69(25) | 24 | 36 | 0.9925<sup>a</sup> |
|  | wt (N2)- *cco-1* RNAi | 119(19) | 38 | 53 | <0.0001<sup>a</sup> |
|  | *his-71(bon54[K36M])- cco-1* RNAi | 73(63) | 40 | 53 | <0.0001<sup>a</sup><br>0.0032<sup>b</sup> |

<sup>a</sup> *p* values for comparisons with wt (N2)- C RNAi.
<sup>b</sup> *p* values for comparisons with wt (N2)- *cco-1* RNAi.

